# Causal mapping reveals a ubiquitin cascade that amplifies WNT signaling in differentiation and cancer

**DOI:** 10.64898/2026.12.18.775265

**Authors:** Karina Smolyar, Yimiao Qu, Reuben A. Saunders, Julia Joung, Dylan Kotliar, Jun Jiang, Kelsey L. Hickey, Gayathri Muthukumar, Joao A. Paulo, K. Christopher Garcia, J. Wade Harper, Kyle M. Loh, Jonathan S. Weissman

**Affiliations:** Whitehead Institute for Biomedical Research, David H. Koch Institute for Integrative Cancer Research, Department of Biology, Massachusetts Institute of Technology; Cambridge, MA, USA; Howard Hughes Medical Institute; Chevy Chase, MD, USA; Department of Developmental Biology, Institute for Stem Cell Biology and Regenerative Medicine, Stanford University; Stanford, CA, USA; Junior Society of Fellows, Harvard University; Cambridge, MA, USA; Division of Rheumatology, Inflammation, and Immunity, Department of Medicine, Brigham and Women’s Hospital, Harvard Medical School; Boston, MA, USA; Center for Data Sciences, Brigham and Women’s Hospital; Boston, MA, USA; Broad Institute of MIT and Harvard; Cambridge, MA, USA; Department of Cell Biology, Harvard Medical School; Boston, MA, USA; Department of Molecular and Cellular Physiology, Department of Structural Biology, Stanford University; Stanford, CA, USA; Insitro; South San Francisco, CA, USA

**Author notes:** Correspondence (J.S.W.), (K.M.L.). These authors contributed equally (Karina Smolyar, Yimiao Qu). These authors contributed equally (Kyle M. Loh, Jonathan S. Weissman).

## Abstract

The first lineage decision during gastrulation is the bifurcation of pluripotent stem cells into ectoderm and primitive streak. To identify its regulators, we combined genome-wide CRISPRi screening, Perturb-seq, and mechanistic studies during human pluripotent stem cell differentiation. Ectoderm differentiation entails multilayered downregulation of pluripotency factor NANOG at the protein, mRNA stability, and transcriptional levels. Primitive streak differentiation instead required a hitherto-unknown mechanism of WNT pathway amplification. The UBA6-UBE2Z-UBR1/2 ubiquitin cascade amplified WNT signaling by promoting the degradation of cytoplasmic E-cadherin tails, thus alleviating their inhibition of WNT effector β-catenin. APC-mutant colorectal carcinoma growth likewise depended on UBE2Z to amplify WNT signaling. We thus discover a new mode of WNT pathway regulation in development and cancer. This reveals a potential vulnerability in otherwise difficult-to-target APC-mutant cancers.

## Main Text

Reciprocal discoveries concerning embryonic development and cancer form a storied history (*1–4*). A deeper understanding of one informs our knowledge of the other. Cancers frequently hijack developmental signaling pathways (*1–4*). For example, colorectal carcinoma is often fueled by hyperactivation of the WNT signaling pathway, which drives cell growth. Loss-of-function *APC* mutations are found in ∼70-80% of colorectal carcinoma (*5*), and lead to constitutive nuclear localization of the WNT transcriptional effector β-catenin (*6, 7*). It has been historically difficult to therapeutically target *APC*-mutant cancers, owing to their permanent nuclear localization of β-catenin (*8*). Through studies of human pluripotent stem cell (hPSC) differentiation, here we discover a new mechanism of WNT signaling amplification. This mechanism is necessary for *APC*-mutant colorectal carcinoma growth, and thus represents a potential vulnerability.

The first embryonic lineage decision during gastrulation is the bifurcation of pluripotent cells into primitive streak or definitive ectoderm cells (*9–17*). This lineage decision sets the foundation for the subsequent formation of all organs. Primitive streak forms the endoderm and mesoderm germ layers (*18, 19*), whereas definitive ectoderm forms the nervous system and skin (*20, 21*). Activation of BMP, FGF, TGFβ, and WNT specifies the primitive streak (*22–32*). Conversely, repression of these four pathways specifies definitive ectoderm, which represents the “default” developmental identity (*14–17, 33*). The intracellular circuitry that actively imparts definitive ectoderm identity in the absence of extracellular inductive signals has been a longstanding curiosity (*34*).

Here we report genome-wide CRISPR interference (CRISPRi) screens to systematically identify regulators of hPSC differentiation into primitive streak and definitive ectoderm, followed by Perturb-seq profiling and mechanistic studies. We discovered that definitive ectoderm specification entails a multi-layered program to suppress the pluripotency transcription factor NANOG at the protein, mRNA stability, and transcriptional levels. This illuminates the long-mysterious intracellular mechanisms that actively promote ectoderm specification in the absence of upstream extracellular cues.

Along the primitive streak trajectory, our screens revealed an unexpected mode of WNT pathway regulation shared between differentiation and cancer. The UBA6–UBE2Z–UBR1/2 ubiquitin cascade amplified WNT signaling during primitive streak differentiation and was required for *APC*-mutant colorectal carcinoma growth. It is known that two parallel brakes restrain the WNT transcriptional effector β-catenin: the destruction complex (including APC (*3, 35, 36*)) and E-cadherin (which binds to, and sequesters, β-catenin (*37–39*)). Mechanistically, we find that the UBA6–UBE2Z–UBR1/2 ubiquitin cascade was necessary for the degradation of E-cadherin intracellular tails. This relieves their inhibition of β-catenin, thus amplifying WNT signaling. Our discovery that *APC*-mutant colorectal carcinoma still depends on UBE2Z for growth may offer a potential future approach to target these cancers and other WNT-dependent cancers.

## Results

### Genome-wide CRISPRi screening to discover regulators of human definitive ectoderm and primitive streak differentiation

We performed genome-wide CRISPRi screening during hPSC differentiation into either primitive streak or definitive ectoderm. Differentiation was induced by simultaneously activating BMP, FGF, TGFβ, and WNT to generate primitive streak (*40*), or by simultaneously inhibiting these four pathways to specify definitive ectoderm (*21*) (**Fig. 1A**). Differentiation respectively yielded >95% pure BRACHYURY^+^ primitive streak (*41*) or >95% pure SOX2^+^ NANOG^-^ definitive ectoderm cells (*20, 21, 42*) within 24 hours, as measured by intracellular flow cytometry (**Fig. 1B-C**).

**Fig. 1.**
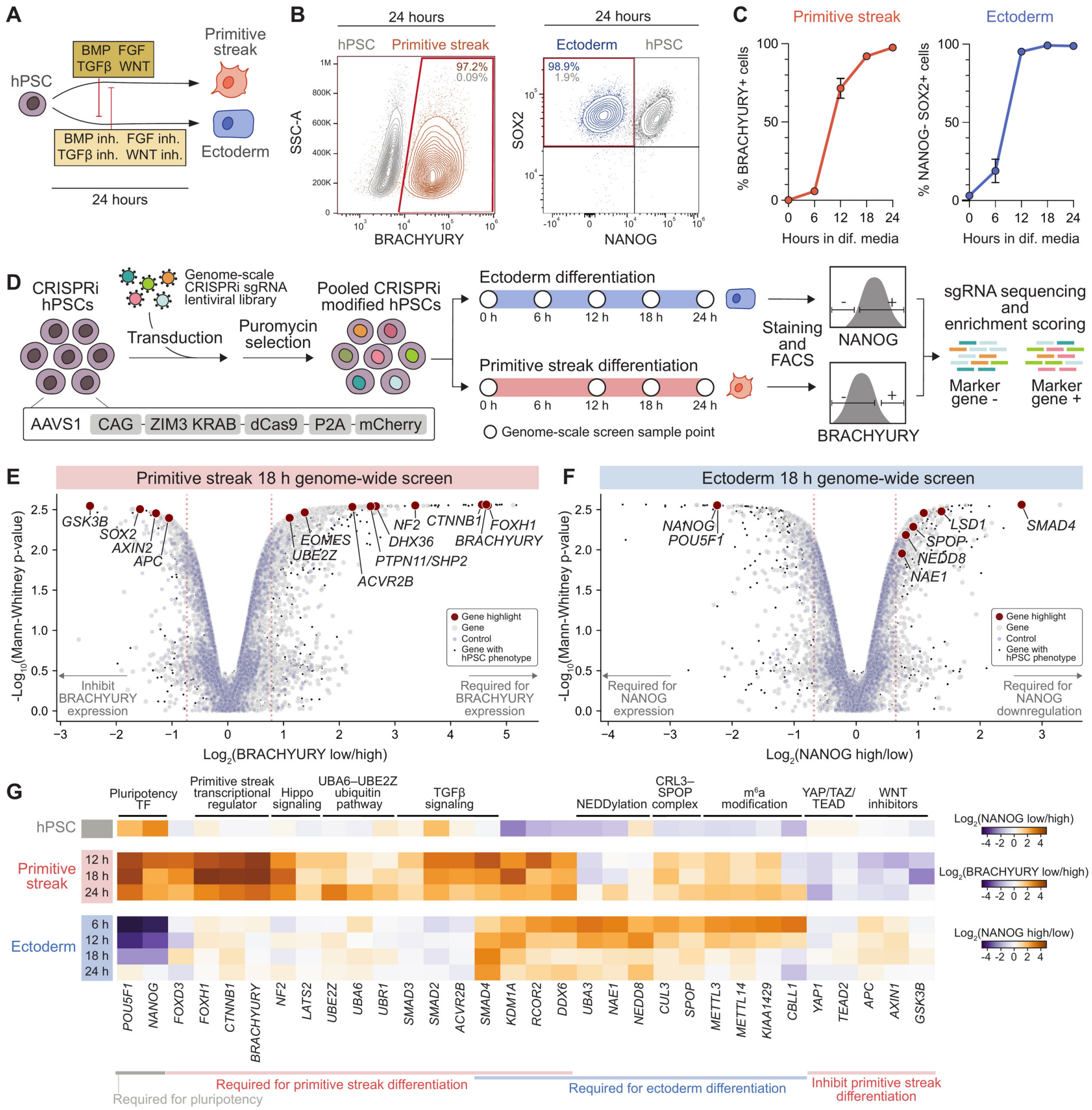
Genome-wide CRISPRi screens identify regulators of primitive streak and definitive ectoderm specification. (**A**) Schematic of hPSC differentiation into primitive streak or definitive ectoderm, induced by activation or inhibition, respectively, of WNT, BMP, FGF, TGFβ. (**B**) Representative flow cytometry plots of intracellular staining of hPSCs after 24 h of differentiation. Left, BRACHYURY versus SSC-A in primitive streak cells (orange, 97.2% BRACHYURY⁺); right, SOX2 versus NANOG in definitive ectoderm cells (blue, 98.9% NANOG⁻SOX2⁺). Undifferentiated hPSCs (grey) are overlaid in both. (**C**) Time-course quantification of lineage marker acquisition by flow cytometry. Left, %BRACHYURY⁺ cells during primitive streak differentiation. Right, %NANOG⁻ SOX2⁺ cells during ectoderm differentiation. Data are mean ± SD of n = 2 independent differentiations; where not visible, error bars are smaller than the timepoint symbol. (**D**) Screening workflow. CRISPRi hPSCs carrying CAG-driven ZIM3 KRAB-dCas9-P2A-mCherry at the AAVS1 safe-harbor locus were transduced with genome-wide sgRNA library, selected with puromycin, and differentiated into either primitive streak or definitive ectoderm cells. At each sample point (open circles), cells were fixed, stained for BRACHYURY or NANOG, and sorted into marker-high and marker-low bins. sgRNA abundance in each bin was quantified by sequencing and used to score each perturbation’s effect on differentiation. (**E**) Volcano plot of gene-level phenotypes after 18 h of primitive streak induction. Grey, targeted genes; purple, non-targeting control pseudo-genes; red, highlighted hits; black, genes with a phenotype in the hPSC screen. Pink dotted lines, ±2 SD of non-targeting controls. Known WNT pathway regulators (e.g., *CTNNB1*), transcription factors (e.g., *BRACHYURY*, *FOXH1*, *EOMES*), and signaling components (e.g., *ACVR2B*, *PTPN11*/*SHP2*) are enriched in the BRACHYURY-low fraction. (**F**) As in (E), for 18 h of ectoderm induction, comparing NANOG-high versus NANOG-low populations. Labeled genes involved in ubiquitin-mediated protein degradation (*SPOP*, *NAE1*, *NEDD8*), chromatin remodeling (*LSD1*), and TGFβ signaling (*SMAD4*) are significantly enriched in the NANOG-high group, suggesting their requirement for NANOG silencing and ectoderm fate acquisition. (**G**) Heatmap of enrichment scores for selected genes (columns) of interest across CRISPRi screens (rows, one per timepoint). Columns are genes, grouped above by functional category and below by inferred requirement; Color encodes enrichment score (Log_2_ fold change of sgRNA abundance), computed separately for each screen as indicated at right. Higher scores indicate a gene was required for marker gene expression that defines each state: maintenance of NANOG in hPSCs, induction of BRACHYURY during primitive streak differentiation, and downregulation of NANOG during ectoderm differentiation.

We established an H1 hPSC line that stably expressed CRISPRi machinery (ZIM3 KRAB-dCas9 (*43*)) from the *AAVS1* safe harbor locus (**Fig. 1D**, **fig. S1A-C**). These CRISPRi hPSCs were lentivirally transduced with the genome-wide hCRISPRi-v2 sgRNA library (*44*), which targets 18,905 protein-coding genes. This mosaic pool of 315 million hPSCs carrying diverse CRISPRi sgRNAs was then exposed to differentiation-inducing cues. High-coverage samples (∼1,000 cells per sgRNA) were collected at 6-hour intervals to resolve differentiation dynamics, which revealed regulators that were transiently required during certain differentiation phases, as discussed below (**Fig. 1D**). At each timepoint, we performed fluorescence-activated cell sorting (FACS) to isolate cells that successfully differentiated or failed to differentiate based on marker protein expression (**fig. S1D-E**). Sequencing was then performed to identify sgRNAs enriched in each population (**fig. S1F-G**). In parallel, we performed genome-wide CRISPRi screening for genes required to maintain undifferentiated hPSCs (**fig. S1E,H**, **table S1**); by excluding such genes, we focused on genes specifically required for differentiation.

Genome-wide CRISPRi screening identified numerous genes that promote, or restrain, primitive streak or ectoderm differentiation (**Fig. 1E-G**, **fig. S1I, fig. S2A**, **table S1**). Lending confidence to our screen, we recovered known roles for TGFβ, FGF, and WNT pathway genes in driving primitive streak differentiation (*9–17*) (**Fig. 1E,G**). Screening also unearthed pathways with less well-established roles in gastrulation *in vivo*. For instance, we discovered the UBA6-UBE2Z ubiquitination cascade (*45*) required for primitive streak induction; we focus on this below (**Fig. 1G**). On the other hand, m^6^A mRNA modification, NEDDylation, and CRL3-SPOP ubiquitin ligase complex components were necessary for definitive ectoderm specification (**Fig. 1G**). Genes required for differentiation were largely lineage restricted. Of 1,513 genes required for differentiation (false discovery rate [FDR] < 0.1), 951 were specific to primitive streak and 413 to ectoderm, while only 149 were shared between both lineages (**fig. S2B-C**). Our screen also revealed genes that *restrained* differentiation. Primitive streak differentiation was inhibited by WNT pathway repressors (*APC*, *AXIN1*, *AXIN2*, and *GSK3B*) (*46*), Hippo pathway transcriptional effectors (*YAP1* (*47, 48*) and *TEAD2*), and genes with no established role in early embryonic specification (such as *TM9SF2* and *SOCS4*) (**Fig. 1E-G**, **fig. S1I**). To validate the results from the genome-wide screen, we re-screened a focused sublibrary of the top 2,250 genes that promoted or inhibited differentiation. Sublibrary screening recovered 91% of genome-wide hits with the same directionality, and gene-level phenotypes were reproducible across all matched screen timepoints (r = 0.51–0.70; **fig. S2D-F**).

### Perturb-seq resolves distinct modes of differentiation failure and shared regulator functions

While our genome-wide CRISPRi screens effectively identified genes required for differentiation, marker-based sorting reduces a complex cell-fate transition to a thresholded readout of a few marker genes. Cells that fail to exit pluripotency, arrest in an intermediate state, or are mis-specified towards an alternative lineage are therefore indistinguishable, despite reflecting distinct gene functions. We thus turned to Perturb-seq (*49*) to transcriptionally profile pools of CRISPRi-perturbed cells exposed to differentiation-inducing cues. We targeted the top ∼500 genes required for ectoderm or primitive streak differentiation with CRISPRi in hPSCs, then induced differentiation and captured each cell’s transcriptome alongside the sgRNA it had received (*49*) (**Fig. 2A-B**, **fig. S3A**). Across both sublibraries, we recovered 167,768 cells bearing a single sgRNA, affording a median of 349 cells per target gene (**fig. S3B-D**). CRISPRi perturbation silenced target genes efficiently, shifting the global transcriptome away from that of control cells carrying non-targeting guides (**fig. S3E-F**). We focused on perturbations that impacted differentiation more so than pluripotency (**fig. S3G-H**). For instance, loss of established primitive streak regulators, including *BRACHYURY* and *CTNNB1* (which encodes the WNT transcriptional effector β-catenin (*36*)), markedly altered the transcriptome of cells undergoing primitive streak differentiation, while leaving pluripotent cells largely unaffected (**fig. S3G**). Similarly, loss of *SMAD4*, canonically known as a shared mediator of TGFβ and BMP signaling (*50, 51*), perturbed ectoderm differentiation (**fig. S3H**). We investigate these genes and their mechanisms below.

**Fig. 2.**
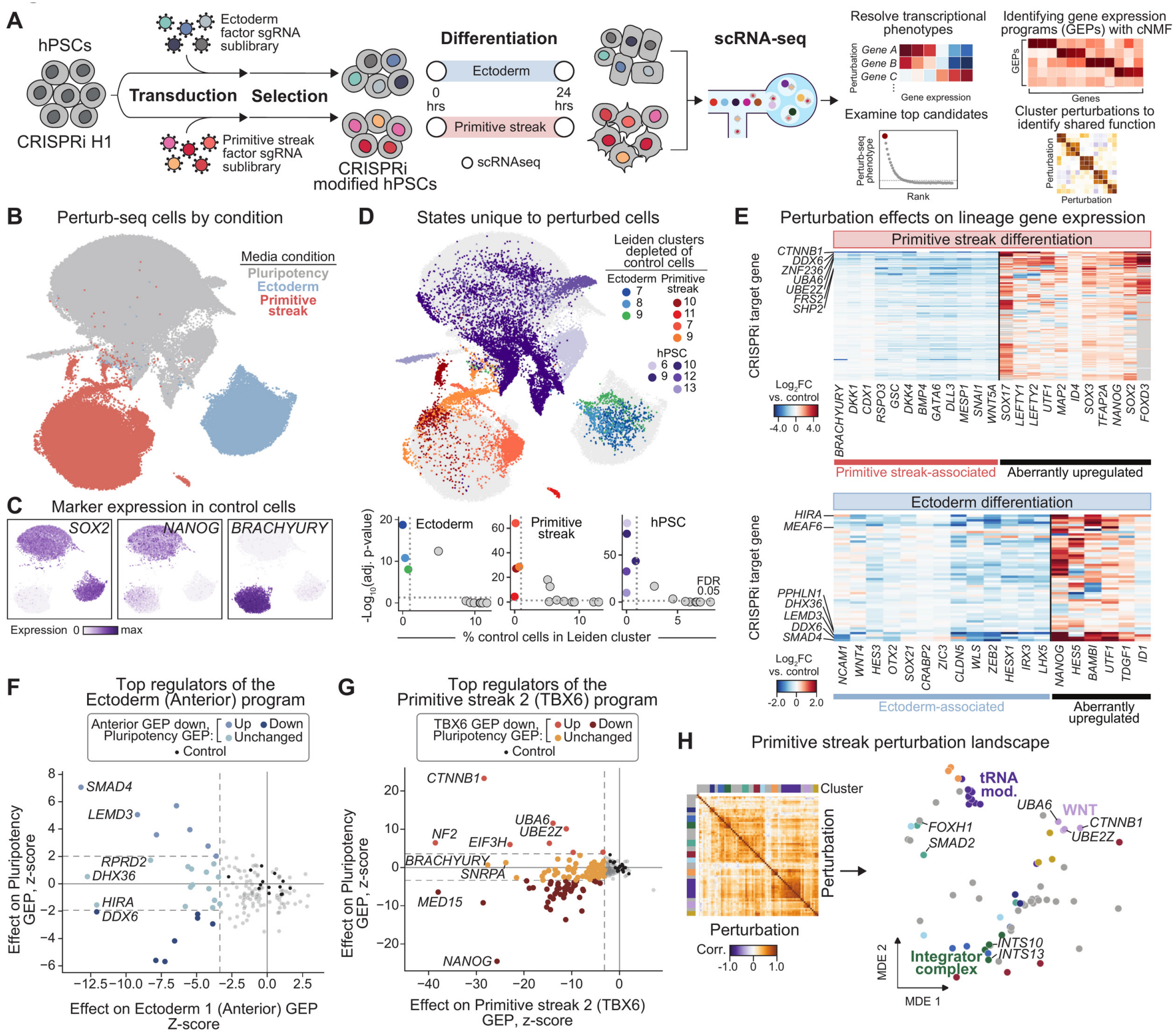
Perturb-seq of essential factors in differentiation to primitive streak and definitive ectoderm. (**A**) Schematic of the Perturb-seq workflow. CRISPRi H1 human pluripotent stem cells (hPSCs) were transduced with pooled sublibraries targeting candidate regulators of primitive streak or ectoderm differentiation. Following selection, cells were exposed to lineage-inducing conditions for 24 hours. Single-cell RNA sequencing was then performed to quantify transcriptomic phenotypes of perturbations across hPSC, primitive streak, and ectoderm states. (**B**) UMAP embedding of cells containing one sgRNA call across the Perturb-seq dataset. Cells are colored by media condition at time of collection: pluripotency media colored grey, primitive streak media colored orange, ectoderm media colored blue. (**C**) Expression of lineage markers in non-targeting control cells, projected onto the embedding in (B). Color, normalized expression scaled per gene. (**D**) Embedding as in (B), highlighting Leiden clusters depleted of non-targeting control cells. Clusters were called as depleted within each condition if they contained ≤1% control cells, were significantly depleted relative to that condition’s baseline control fraction (one-sided binomial test, Benjamini–Hochberg-corrected across clusters, p adj. < 0.05), and contained at least 100 cells. Qualifying clusters are colored; all other cells are grey. Below, the percentage of control cells in each Leiden cluster plotted against −log_10_ adjusted p-value from the depletion test, shown separately for each condition. Colored points, clusters meeting all three criteria; dashed lines, thresholds. (**E**) Marker and aberrant gene expression across perturbations in Perturb-seq screens. Heatmap of pseudobulk log2 fold-change relative to non-targeting control (color scale; red = induced, blue = suppressed) for perturbations with significant transcriptional phenotypes by E-distance test (rows), across two gene blocks (columns): marker gene induction (left) and aberrant induction (right, genes low/absent in control cells that are significantly induced by perturbations). Genes are hierarchically clustered within each block; perturbations are clustered by their aberrant-induction (right-block) profile. Grey indicates the gene’s expression was undetected in that perturbation’s population. (**F**) Effect of definitive ectoderm perturbations on two gene expression programs (GEPs). Each point is one CRISPRi target gene, plotted as the rank-sum z-score of Ectoderm (Anterior) GEP usage (x-axis) against Pluripotency GEP usage z-score (y-axis), relative to non-targeting control sgRNAs. Negative values indicate reduced usage of the indicated program. GEPs were identified by consensus non-negative matrix factorization. Perturbations with a significant transcriptional phenotype by energy distance test shown. Colored points, top regulators of Ectoderm (Anterior) GEP. (**G**) As in (F), for primitive streak perturbations, plotted as Primitive streak 2 (TBX6) GEP usage (x-axis) against Pluripotency GEP usage z-score (y-axis). (**H**) Clustering of primitive streak perturbation phenotypes. Left, pairwise Pearson correlation between perturbations, hierarchically clustered. Colored bars next to the matrix indicate cluster assignments. Right, minimum-distortion embedding of perturbation profiles, where each point is one CRISPRi target gene. Points are colored by cluster assignment; grey, perturbations not assigned to a cluster. Selected genes are labelled. Perturbations shown have a significant transcriptional phenotype by energy distance test.

Whereas control cells expressed the expected lineage markers (**Fig. 2C**, **fig. S3I**), certain CRISPRi-perturbed cells accessed transcriptional states essentially absent from controls, reflecting derailment of differentiation (**Fig. 2D**). In both primitive streak and definitive ectoderm, CRISPRi knockdown of various regulators compromised differentiation, downregulating respective lineage markers and aberrantly upregulating genes associated with pluripotency and other states (**Fig. 2E**). For instance, we discovered that *LEMD3/MAN1*—an inner nuclear membrane protein that represses BMP and TGFβ signaling by sequestering SMAD1/5/9 and SMAD2/3, respectively (*52–54*)—was required for appropriate ectoderm differentiation (**Fig. 2E**). This is consistent with the requirement for BMP and TGFβ inhibition during ectoderm specification (*14–17, 33*), and suggests an intracellular mechanism to enact such inhibition.

To understand how differentiation is derailed upon loss of key regulators, we used consensus non-negative matrix factorization (cNMF) to decompose Perturb-seq transcriptomes into gene expression programs (GEPs) that captured recurrent, co-varying patterns of gene expression across cells(*55*). This revealed 25 GEPs: some were linked with primitive streak and ectoderm identity, and others captured general processes like cell cycle and stress response (**fig. S3J-N, table S2**). The pluripotency GEP, comprising pluripotency factors alongside translation and biosynthesis genes, was most active in hPSCs and declined upon differentiation (**fig. S3J-L**). Perturbed cells exhibited two principal defects: failure to activate lineage programs and/or failure to extinguish the pluripotency program. For example, when cells depleted of *SMAD4* or *LEMD3*—both components of TGFβ/BMP signal transduction—were exposed to ectoderm-inducing media, the pluripotency program was incompletely extinguished and the anterior ectoderm program failed to fully activate (**Fig. 2F**). During primitive streak differentiation, knocking down *CTNNB1*, *UBA6* or *UBE2Z* resulted in persistent pluripotency program activity and defective activation of primitive streak gene programs (**Fig. 2G**). By contrast, cells subject to other perturbations—including *BRACHYURY* knockdown—could exit pluripotency, yet failed to activate primitive streak programs (**Fig. 2G**).

Next, we clustered CRISPRi perturbations by their transcriptional phenotypes to identify differentiation regulators with shared functions (**Fig. 2H**). This revealed discrete regulatory modules: during primitive streak differentiation, separate clusters were observed upon knockdown of FGF pathway genes (*FRS2* and *PTPN11/SHP2*), TGFβ pathway genes (*SMAD2* and *FOXH1*), or integrator complex genes (*INTS10* and *INTS13*).

Intriguingly, perturbations targeting the WNT transcriptional effector *CTNNB1* clustered with those targeting *UBA6* and *UBE2Z*, two genes that were not previously associated with primitive streak determination (**Fig. 2H**). This nominated *UBA6* and *UBE2Z* as new potential regulators of primitive streak differentiation and WNT signaling, which we explore further below. Having identified new candidate regulators of differentiation through genome-wide CRISPRi screening and Perturb-seq, we next devoted attention to their molecular mechanisms.

### Mechanisms of rapid NANOG mRNA and protein destruction during ectoderm induction

The intracellular mechanisms of ectoderm formation are of particular interest (*34*), given that ectoderm formation is presumed to reflect the “default” differentiation pathway engaged in the absence of extracellular signaling (*14–17, 33*). Pluripotency transcription factor NANOG blocks ectoderm formation (*56–58*), and accordingly, NANOG is eliminated during definitive ectoderm specification *in vivo* (*20, 42, 59*). NANOG mRNA and protein rapidly decrease within hours of ectoderm differentiation *in vitro* (**Fig. 3A**). We therefore sought post-transcriptional or post-translational mechanisms that drive this rapid clearance. Because such machinery acts on a pre-existing pool of NANOG transcripts and protein, we reasoned that its requirement would be strongest early in differentiation and accordingly classified screen phenotypes by their temporal profile: factors required specifically during early differentiation (at the 6-hour timepoint), specifically during late differentiation (at the 24-hour timepoint), or throughout differentiation (**fig. S4A-B**). Within the early class, we focused on genes with functions in RNA or protein turnover (**fig. S4C**). Genome-wide screening revealed three pathways whose knockdown left NANOG protein elevated at 6 hours of ectoderm induction, with diminishing effects at later timepoints: m^6^A machinery (*METTL3*, *METTL14*, *CBLL1/HAKAI*, *KIAA1429/VIRMA*, and *YTHDF2*; **Fig. 3B-C, fig. S4D**), NEDDylation components (*NEDD8*, *UBA3*, and *NAE1*; **Fig. 3D**), and ubiquitin cascade components (*SPOP* and *CUL3*; **Fig. 3E-G**). These factors had little effect on NANOG expression in hPSCs, indicating that their requirement is largely specific to ectoderm differentiation (**fig. S4E**). Our human differentiation results are consistent with past discoveries that mouse *Nanog* mRNA is degraded through m^6^A-mediated decay (*60, 61*).

**Fig. 3.**
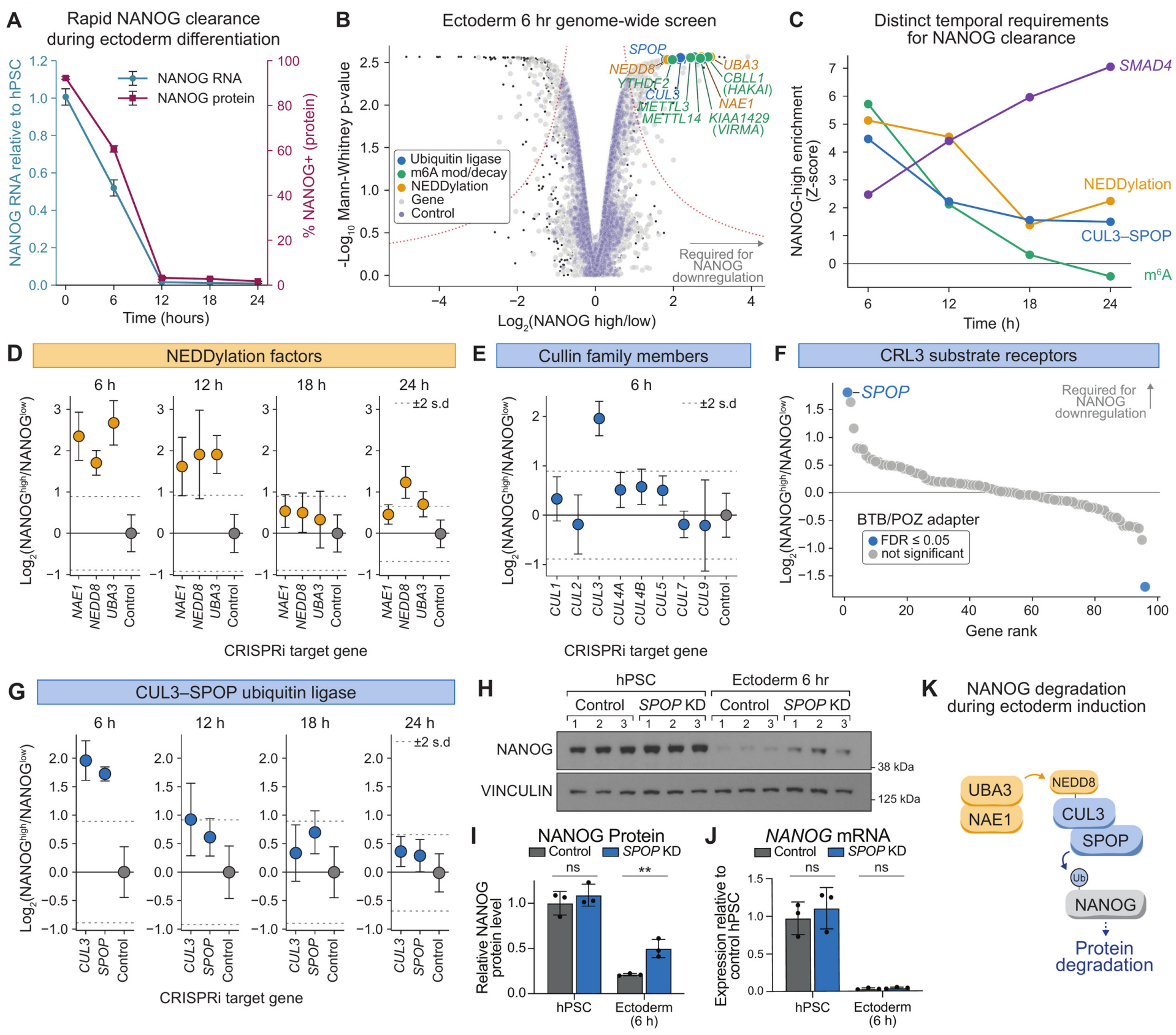
NANOG RNA and protein degradation during early differentiation to definitive ectoderm. (**A**) *NANOG* mRNA and protein during ectoderm differentiation. mRNA measured by qPCR, plotted relative to hPSCs (left axis); protein measured by intracellular antibody staining and flow cytometry, plotted as percentage of NANOG-positive cells (right axis). Mean ± SEM; mRNA, n = 8 (two non-targeting sgRNAs, 4 biological replicates); protein, n = 6 (two non-targeting sgRNAs, 3 biological replicates). (**B**) Volcano plot of gene-level phenotypes from the genome-wide CRISPRi screen at 6 h of ectoderm differentiation. Grey, targeted genes; purple, non-targeting control pseudo-genes; black, genes with a phenotype in the hPSC screen; genes of interest colored by pathway. Curved dotted lines, 10% FDR. (**C**) Temporal profiles of pathway-level screen phenotypes across ectoderm timepoints. Z-score of sgRNA enrichment log_2_(NANOG high/low) normalized to the non-targeting sgRNA distribution at each timepoint. Pathway lines show the median Z-score of member genes: m^6^A, writer complex (*METTL3*, *METTL14*, *WTAP*, *VIRMA*, *ZC3H13*, *CBLL1*) and the decay reader *YTHDF2*; NEDDylation (*NAE1*, *UBA3*, *UBE2M*, *NEDD8*); CUL3–SPOP ubiquitin ligase complex (*CUL3*, *SPOP*). *SMAD4* is shown individually. (**D**) NEDDylation factor phenotypes at each ectoderm genome-wide screen timepoint. Points, mean of sgRNA-level phenotypes per gene; error bars, SD across sgRNAs (n = 5 sgRNAs per gene). Dotted lines, ±2 SD of the non-targeting sgRNA distribution at that timepoint. (**E**) As in (D), for cullin family members at 6 h of ectoderm differentiation. (**F**) CRL3 substrate receptors (n = 97) annotated as high-confidence in the human E3-ome(*68*), ranked by phenotype in the 6 h ectoderm screen. Positive values indicate genes required for NANOG downregulation, among which SPOP was the only significant hit. Blue, FDR ≤ 0.05; grey, not significant. (**G**) As in (D), for *CUL3* and *SPOP* at each ectoderm screen timepoint. (**H**) NANOG protein in control and SPOP-knockdown cells, in hPSCs and at 6 h of ectoderm differentiation, measured by western blot. VINCULIN, loading control. n = 3 biological replicates. (**I**) Quantification of (H). NANOG signal normalized to VINCULIN and plotted relative to control hPSCs. Mean ± SD, n = 3 independent biological replicates. Two-way ANOVA on log2-transformed values with Šídák’s multiple comparisons test; sgRNA × differentiation state interaction, p = 0.0012. **p < 0.01; ns, not significant. (**J**) NANOG mRNA in the same conditions as (H), measured by qPCR and plotted relative to control hPSCs. Mean ± SD, n = 3 independent biological replicates. Two-way ANOVA on log2-transformed values; sgRNA × differentiation state interaction, p = 0.61. ns, not significant. (**K**) Model. NEDDylation of CUL3 activates the CUL3–SPOP ubiquitin ligase, which ubiquitinates NANOG for degradation during ectoderm induction.

The NANOG protein is short-lived (*62*), and intriguingly we observed that NEDDylation was required to eliminate NANOG protein during early ectoderm differentiation (**Fig. 3D**). NEDDylation is required for the assembly of cullin-RING ligases that degrade proteins (*63*). Which cullin family member drives ectoderm differentiation? Genome-wide CRISPRi screening revealed that specifically the *CUL3* gene was required for NANOG downregulation (**Fig. 3E**). A BTB-family substrate receptor imparts CUL3-RING ligases with specificity in terms of which protein substrate to degrade (*64–67*). *SPOP* was the sole BTB-family gene (*68*) required for early ectoderm differentiation in our genome-wide CRISPRi screen (**Fig. 3F-G**). Indeed, CRISPRi knockdown of *SPOP* led to an ∼2-fold elevation of NANOG protein upon 6 hours of ectoderm differentiation (**Fig. 3H-I, fig. S4F-H**), without impeding *NANOG* mRNA downregulation (**Fig. 3J**). The NANOG protein contains an SPOP degron (*69, 70*), consistent with a model wherein NANOG stability is directly regulated by SPOP. Our findings establish a role for SPOP in rapid NANOG clearance during ectoderm differentiation, extending a mechanism previously described in prostate cancer cells (*69, 70*) to a developmental cell-fate transition.

Together, these results delineate post-transcriptional and post-translational pathways required for rapid NANOG clearance upon acute ectoderm differentiation. We suggest that NEDDylation of CUL3 licenses the SPOP-CUL3 ubiquitin ligase to degrade NANOG protein during the first hours of ectoderm induction (**Fig. 3K**), while m^6^A-dependent mRNA decay clears NANOG transcripts in parallel. However, the requirement for these pathways for NANOG downregulation diminished at later ectoderm differentiation timepoints (**Fig. 3C-D**, **Fig. 3G**), with NANOG ultimately eliminated despite their compromise (**fig. S4I**).

### SMAD4 directly binds to, and transcriptionally represses, *NANOG* to complete ectoderm specification

Beyond the protein- and mRNA-clearance mechanisms above, we discovered that *NANOG* is also transcriptionally downregulated. Our genome-wide CRISPRi screens revealed that complete *NANOG* extinction requires SMAD4 (**Fig. 1F-G**, **Fig. 3C**, **fig. S5A**). In our Perturb-seq screen, *SMAD4* emerged as the top gene required for the transcriptional downregulation of *NANOG* upon 24 hours of ectoderm differentiation (**Fig. 4A**). This was surprising, because SMAD4 is well known to mediate the effects of TGFβ and BMP pathway *activation* (*50, 51*), but what is its role in ectoderm differentiation, which requires the *inhibition* of TGFβ and BMP?

**Fig. 4.**
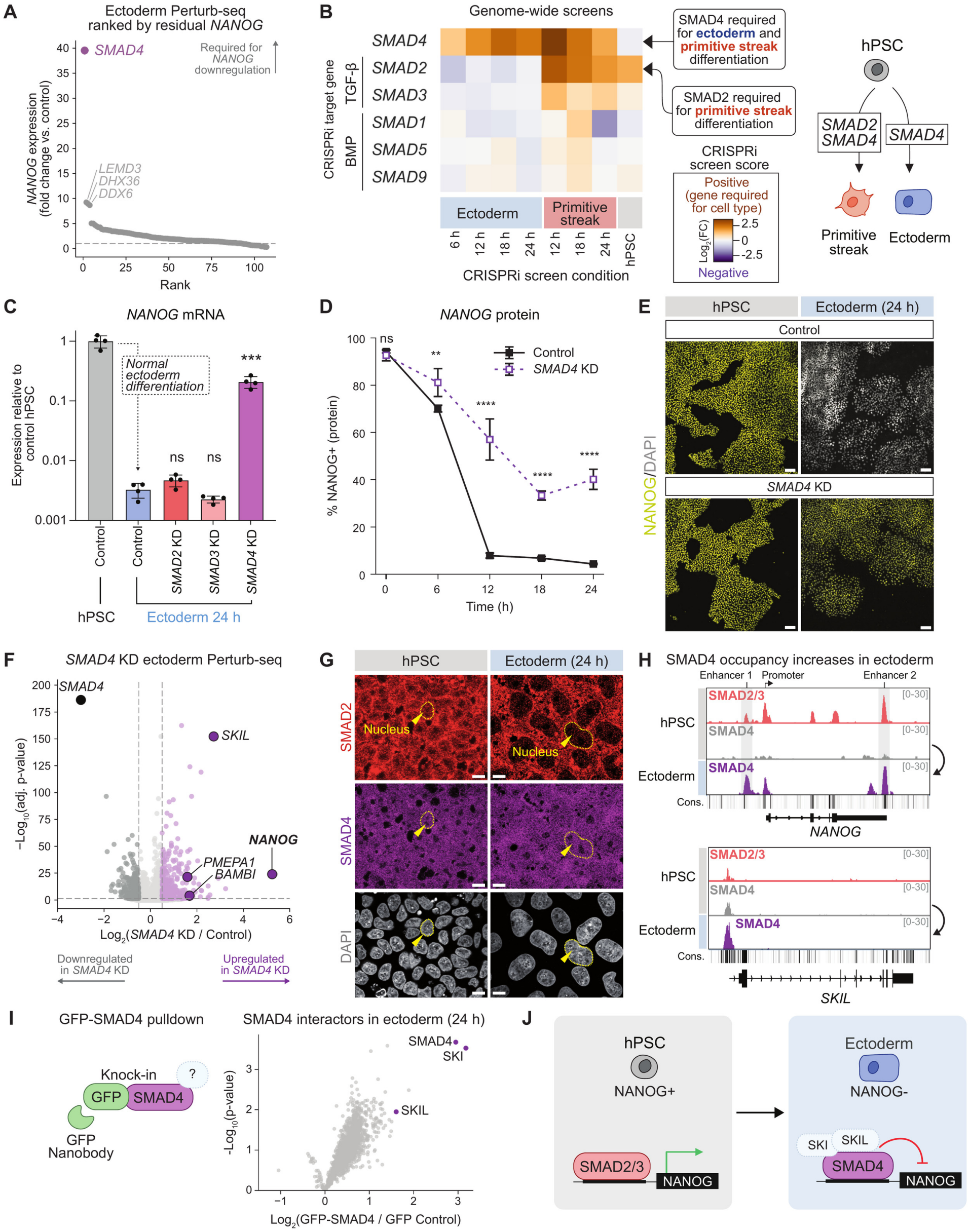
SMAD4 required for robust NANOG silencing during differentiation to definitive ectoderm. (**A**) Ectoderm Perturb-seq perturbations ranked by *NANOG* expression relative to control ectoderm. Each point is one CRISPRi target gene (n = 107 genes with ≥50 cells), plotted as pseudobulk *NANOG* fold change relative to non-targeting controls. Dashed line, control level. *SMAD4* ranks first, followed by *LEMD3*, *DHX36* and *DDX6*. (**B**) CRISPRi screen phenotypes for TGFβ and BMP pathway SMADs across genome-wide screens. In each screen, positive values denote genes required for that cell identity: downregulation of NANOG in ectoderm, induction of BRACHYURY in primitive streak, and maintenance of NANOG in hPSCs. Right, summary schematic. (**C**) *NANOG* mRNA at 24 h of ectoderm differentiation in control and *SMAD2*-, *SMAD3*-, and *SMAD4*-knockdown cells, measured by qPCR and plotted relative to control hPSCs. Points, technical duplicates from each of n = 2 independent differentiations performed in parallel; bars, mean ± SD; statistics performed on biological replicate means. One-way ANOVA on log₂-transformed values with Dunnett’s multiple comparisons test against control ectoderm; ***p < 0.001; ns, not significant. Both sgRNAs per target gene are shown in fig. S5C. (**D**) NANOG-positive cells over 24 h of ectoderm differentiation in control and *SMAD4*-knockdown cells, measured by flow cytometry. Mean ± SEM; control, n = 6 (2 non-targeting sgRNAs × 3 independent differentiations), the same control data shown in Fig. 3A; *SMAD4* KD, n = 2 independent differentiations. Two-way ANOVA with Bonferroni-corrected comparisons at each timepoint; ns, not significant; **p < 0.01; ****p < 0.0001. (**E**) NANOG immunofluorescence in control and *SMAD4*-knockdown cells, in hPSCs and at 24 h of ectoderm differentiation. NANOG, yellow; DAPI, grey. Scale bars, 100 µm. (**F**) Volcano plot of differential gene expression in *SMAD4*-knockdown cells exposed to ectoderm media for 24 h, measured by Perturb-seq. Purple, significantly upregulated in *SMAD4* knockdown; dark grey, significantly downregulated; light grey, not significant; black, *SMAD4* itself. Dotted lines, adjusted p = 0.05 and |log2 fold change| = 0.5. *NANOG*, *SKIL*, *PMEPA1* and *BAMBI* are among the genes upregulated upon *SMAD4* loss. (**G**) SMAD2 and SMAD4 immunofluorescence in hPSCs and at 24 h of ectoderm differentiation. SMAD2, red; SMAD4, magenta; DAPI, grey. Representative nuclei are outlined. Scale bar, 10 µm. (**H**) SMAD2/3 and SMAD4 occupancy at the *NANOG* and *SKIL* loci. SMAD2/3 in hPSCs, from published ChIP-seq in H9 hPSCs (*84*); SMAD4 in hPSCs and at 24 h of ectoderm differentiation, measured by CUT&RUN. Signal range shown at right of each track; conservation track below. Annotated regulatory regions at the NANOG locus are shaded. (**I**) SMAD4 interactors in ectoderm cells. Left, schematic: endogenously GFP-tagged SMAD4 in the RUES2 hPSC line was isolated by GFP nanobody pulldown and interactors identified by mass spectrometry. Right, each point is one protein, plotted as log2 fold change in GFP-SMAD4 over GFP-only against −log10 p-value. SKI and SKIL are enriched. n = 3 replicates. (**J**) Model. In hPSCs, SMAD2/3 occupy *NANOG* and support its expression. During ectoderm differentiation, SMAD4 accumulates at *NANOG* and represses transcription together with corepressors SKI and SKIL.

A role for SMAD4 in primitive streak differentiation is well established. Upon TGFβ treatment, SMAD2 and SMAD3 enter the nucleus and multimerize with SMAD4 to activate TGFβ target genes (*50, 51*) and induce primitive streak (*28–30, 40, 71, 72*). Indeed, our genome-wide CRISPRi screens confirmed known roles for TGFβ pathway components (*30, 73, 74*), including *SMAD2* (*75, 76*) and *SMAD4* (*77, 78*), in driving primitive streak differentiation *in vitro* (**Fig. 4B, fig. S5B**).

Nevertheless, we revealed that SMAD4 was also critical for definitive ectoderm specification. Upon exposure to ectoderm media, wild-type hPSCs sharply silenced *NANOG*, whereas *SMAD4*-deficient hPSCs failed to fully silence *NANOG* (**Fig. 4C-E**). By contrast, *NANOG* was appropriately decreased in *SMAD2*- or *SMAD3*-deficient ectoderm cells (**Fig. 4C, fig. S5C**). This evinces a unique function of *SMAD4* during ectoderm differentiation, distinct from that of *SMAD2* or *SMAD3*. Consistent with this, Perturb-seq revealed that *NANOG* failed to be downregulated in *SMAD4*-deficient ectoderm cells, such that it was the most strongly upregulated transcript relative to control ectoderm (**Fig. 4F**). This defect extended beyond *NANOG*. *SMAD4*-deficient ectoderm cells also retained expression of other pluripotency-associated genes, including *UTF1* and *TDGF1*/*CRIPTO* (**fig. S5D**). More broadly, across perturbations profiled by Perturb-seq during ectoderm differentiation, *SMAD4*-deficient cells showed the strongest retention of the pluripotency GEP and among the strongest failures to activate ectoderm programs during ectoderm differentiation (**Fig. 2F**). In summary, SMAD4 represses *NANOG* upon ectoderm differentiation, piquing the question of whether such repression is direct or indirect.

Nuclear SMAD4 was detected in ectoderm, despite the inhibition of the two main upstream inputs of SMAD4: TGFβ and BMP signaling (*59, 79*) (**Fig. 4G**). Indeed, SMAD4 resides in the nucleus despite TGFβ inhibition in other cell-types (*80, 81*), although in these past studies, it remained possible that BMP signaling remained active due to serum ligands (*82*). Whereas SMAD4 was partially nuclear in ectoderm, SMAD2 was confined to the cytoplasm upon ectoderm differentiation, as expected (*50, 51*) (**Fig. 4G**). If SMAD4 is localized to the nucleus of ectoderm cells, which genomic loci does it occupy?

Ectoderm differentiation redistributed SMAD4 across the genome within 24 hours, as mapped by CUT&RUN (*83*) (**Fig. 4H**, **fig. S5E**). In hPSCs, *NANOG* was predominantly bound by SMAD2 (*84*), but to a lesser degree by SMAD4 (**Fig. 4H**). This is consistent with the finding that *SMAD4* is dispensable for *NANOG* expression in hPSCs (*85*) (**Fig. 4B,D**, **fig. S5F**). However, ectoderm differentiation triggered substantial SMAD4 accumulation at the *NANOG* promoter (*57, 86*) and enhancer elements (*87*) (**Fig. 4H**). Beyond *NANOG*, SMAD4 also directly bound to, and silenced, TGFβ target genes *PMEPA1* (*88*), *BAMBI* (*89*), and *SKIL* (*90*) in ectoderm cells (**Fig. 4H**, **fig. S5E**); these genes failed to be transcriptionally downregulated upon *SMAD4* loss (**Fig. 4F**, **fig. S5G-H**). Notably, in the absence of TGFβ signaling, SMAD4 can repress target genes by recruiting SKI and SKIL (*81, 90–92*). In RUES2 hPSCs, endogenously-tagged SMAD4 (*93*) directly interacted with SKI and SKIL in ectoderm cells, as shown by co-immunoprecipitation followed by mass spectrometry (**Fig. 4I**, **fig. S5I-J**).

Taken together, our results support a model wherein SMAD4 directly represses *NANOG* to enable ectoderm differentiation *in vitro*, in the absence of TGFβ and BMP signaling (**Fig. 4J**). This may help explain the longstanding curiosity of why early neural development is profoundly impaired upon *Smad4* deletion in mouse pluripotent cells *in vivo* (*77, 94*), even though ectoderm is specified by TGFβ and BMP inhibition *in vivo* (*13–17, 33*).

### UBE2Z amplifies WNT signaling during primitive streak differentiation

Along the primitive streak trajectory, our genome-wide CRISPRi screens revealed that an E1 ubiquitin-activating enzyme (*UBA6*) and an E2 ubiquitin-conjugating enzyme (*UBE2Z*) promoted primitive streak differentiation (**Fig. 5A**, **fig. S6A**). This E1–E2 pair has no known role in differentiation. As noted above, Perturb-seq revealed that loss of *UBA6*, *UBE2Z*, and the WNT effector *CTNNB1* transcriptionally phenocopied (**Fig. 2H**), implying this E1–E2 pair might promote WNT signaling.

**Fig. 5.**
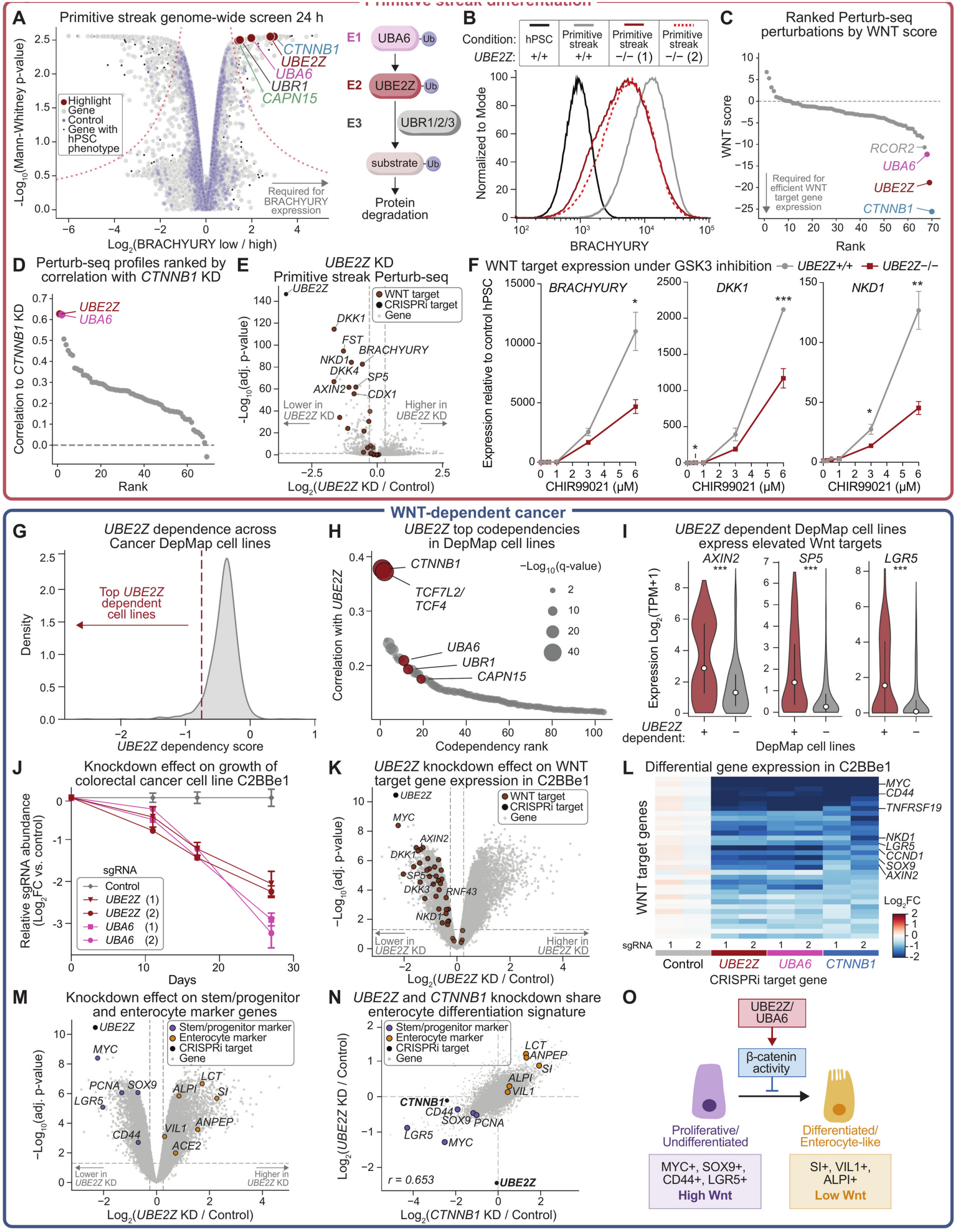
UBE2Z amplifies WNT signaling during primitive streak differentiation and in WNT-dependent cancers. (**A**) Volcano plot of gene-level phenotypes from the genome-wide CRISPRi screen at 24 h of primitive streak differentiation, plotted as in Fig. 1E. *CTNNB1*, *UBE2Z*, *UBA6*, *UBR1* and *CAPN15* are labeled. Right, schematic of the cascade: the E1 UBA6 activates ubiquitin, the E2 UBE2Z conjugates it, and the E3 ligases UBR1/2/3 transfer it to substrates. (**B**) BRACHYURY protein in wild-type and two *UBE2Z*-/- clones at 24 h of primitive streak differentiation, measured by intracellular antibody staining and flow cytometry. Undifferentiated hPSCs shown for reference. Normalized to mode. (**C**) Perturb-seq perturbations ranked by WNT score, a composite measure of WNT target gene expression defined in table S4. (**D**) Perturb-seq perturbations during primitive streak differentiation, ranked by similarity of their transcriptional phenotype to *CTNNB1* knockdown. Similarity is the Pearson correlation of pseudobulk log2 fold changes relative to non-targeting controls, computed across the top 2,000 variable genes. Each point is one CRISPRi target gene; only perturbations with a significant energy distance are shown, and *CTNNB1* itself is excluded. (**E**) Volcano plot of transcriptome-wide effects of *UBE2Z* knockdown during primitive streak differentiation, measured by Perturb-seq. Dark red, WNT target genes; black, the CRISPRi target; grey, all other genes. (**F**) WNT target gene expression in UBE2Z⁺/⁺ and UBE2Z⁻/⁻ hPSCs treated with the indicated concentrations of the GSK3 inhibitor CHIR99021 for 24 h, measured by qPCR and plotted relative to control hPSCs. Mean ± SD, n = 4 independent differentiations performed in parallel; two-tailed unpaired t-test, *p < 0.05, **p < 0.01, ***p < 0.001. (**G**) Distribution of *UBE2Z* gene effect scores across 1,361 cancer cell lines (CRISPR, DepMap Public 26Q3+Score, Chronos). Dashed line, score of −0.75; the 80 cell lines below this threshold were classified as UBE2Z-dependent. (**H**) Genes whose dependency profiles correlate with *UBE2Z* across DepMap cell lines, ranked by Pearson correlation. All 104 genes with a positive correlation and Benjamini–Hochberg q < 0.1 are shown, as reported by DepMap. Point size, −log10(q-value). *CTNNB1*, *TCF7L2*/*TCF4*, *UBA6*, *UBR1* and *CAPN15* are highlighted. (**I**) Expression of canonical WNT target genes in UBE2Z-dependent versus remaining cancer cell lines, shown as log2(TPM+1) from DepMap Public 26Q3 RNA-seq. Of the 80 UBE2Z-dependent lines, 76 had expression data (remaining lines, n = 1,216). *AXIN2*, *SP5* and *LGR5* were selected as direct transcriptional targets of β-catenin/TCF. White circles, median; black bars, interquartile range. Two-sided Mann–Whitney U test: *AXIN2*, p = 2.0 × 10^-9^; *SP5*, p = 2.4 × 10^-11^; *LGR5*, p = 7.9 × 10^-8^. ***p < 0.001. (**J**) Growth of C2BBe1 cells carrying the indicated CRISPRi sgRNAs, measured as relative sgRNA abundance over time and plotted as log2 fold change versus control sgRNAs. Two sgRNAs per gene. Mean ± SD, n = 2. (**K**) Effect of *UBE2Z* knockdown on gene expression in C2BBe1 cells after 9 days of knockdown, measured by RNA-seq. Each point is one gene, plotted as log2 fold change relative to control sgRNAs against −log10 adjusted p-value. Dark red, WNT target genes (curated WNT targets significantly downregulated upon *CTNNB1* knockdown; n = 39 detected); black, the CRISPRi target; grey, all other genes. Dashed lines, adjusted p-value = 0.05 and |log2 fold change| = 0.25. WNT target genes enriched among significantly downregulated genes: 34 of 39 (87%) compared with 4,123 of 16,300 (25%) of all detected genes (odds ratio = 20.2, p = 6.5 × 10^-16^, two-sided Fisher’s exact test). (**L**) WNT target gene expression in C2BBe1 cells carrying the indicated CRISPRi sgRNAs, measured by RNA-seq after 11 days of knockdown. Color indicates log2 fold change relative to the mean of control sgRNAs. Two independent sgRNAs per gene. (**M**) As in (K) with stem/progenitor markers (purple) and enterocyte markers (orange) highlighted. (**N**) Comparison of transcriptional phenotypes following 5 days of *UBE2Z* or *CTNNB1* knockdown in C2BBe1 cells, measured by RNA-seq. Each point is one gene, plotted as log2 fold change relative to control sgRNAs. Stem/progenitor markers, purple; enterocyte markers, orange; CRISPRi targets, black. Pearson r = 0.653. (**O**) Model. UBE2Z and UBA6 sustain β-catenin activity in colorectal carcinoma cells; their loss reduces WNT target gene expression and shifts cells from a proliferative, stem/progenitor-like state toward a differentiated, enterocyte-like state.

*UBE2Z* deletion impaired primitive streak induction, but spared undifferentiated hPSCs and definitive ectoderm differentiation (**Fig. 5B**, **fig. S6B-C**). This points to a state-specific requirement for UBE2Z in primitive streak, rather than a general one shared across cell states. While *UBA6* and *UBE2Z* are expressed before and after differentiation (**fig. S6D-E**), they were selectively required for primitive streak differentiation. Humans encode two E1 ubiquitin-activating enzymes: the evolutionarily ancient UBA1 supports most cellular ubiquitination, whereas UBA6 emerged more recently in evolution (*95–97*). Most E2 enzymes are charged with ubiquitin by UBA1, whereas UBE2Z is exclusively charged by UBA6 (*95*). UBA6 and UBE2Z can also act together as an E1–E2 pair to conjugate the ubiquitin-like modifier FAT10 (encoded by *UBD*) to substrates (*98, 99*). However, we detected no *UBD* expression in hPSCs or primitive streak cells (**fig. S6D-E**) indicating that this cascade likely acts through ubiquitin.

Given that the biological functions of UBE2Z remain largely obscure, we exploited our Perturb-seq resource to explore its mechanism of action. Perturb-seq revealed that *UBA6* or *UBE2Z* knockdown limited activation of a WNT transcriptional program during primitive streak induction (**Fig. 5C, table S4**). Among the perturbations explored by Perturb-seq, the transcriptional effects of *UBA6* or *UBE2Z* knockdown were most correlated with those observed after *CTNNB1* knockdown (**Fig. 5D**, **fig. S6F**).

We thus hypothesized that UBA6 and UBE2Z promote WNT signaling. Indeed, *UBA6* or *UBE2Z* knockdown impaired the expression of archetypical WNT pathway target genes (e.g., *AXIN2*, *SP5*, *NKD1*, and *DKK1*) (*100*) upon primitive streak differentiation, thus phenocopying *CTNNB1* knockdown (**Fig. 5E**, **fig. S6G-H**). Additionally, *UBE2Z*-/- hPSCs subjected to primitive streak induction experienced a ∼2- to 4-fold reduction in the expression of WNT target genes *AXIN2*, *SP5*, and *DKK1* (**fig. S6I**). *UBE2Z*-/- hPSCs also exhibited defective WNT target gene expression when challenged with extracellular WNT pathway agonists (*101*) or a small-molecule GSK3 inhibitor (*102*) (**Fig. 5F, fig. S6J**). Taken together, these results indicate that UBE2Z amplifies WNT signaling.

### UBE2Z sustains WNT signaling and growth in WNT-dependent cancer cells

Given that UBE2Z amplifies WNT signaling during primitive streak differentiation, we asked whether this mechanism extends to cancer, as WNT is required for certain cancers to grow (*2, 3, 46, 103, 104*). Our analysis of the Cancer Dependency Map (DepMap) (*105*) identified 80 of 1,361 cancer cell lines whose growth strongly depended on *UBE2Z* (**Fig. 5G**; Chronos gene effect score < −0.75). Genes whose loss affects cell fitness similarly across many cell lines, a pattern termed codependency, often act in the same pathway or complex. Across DepMap cell lines, *UBE2Z*’s top two codependencies were the WNT transcriptional effectors *CTNNB1* and *TCF7L2/TCF4*: cell lines that required *UBE2Z* for growth largely also required these two genes (**Fig. 5H**, **fig. S7A**). *UBE2Z*-dependent cancer cells were codependent on *UBA6*, consistent with a shared requirement for this ubiquitination cascade in cancer cells (**Fig. 5H**). In summary, a subset of cancer cell lines strongly depends on *UBE2Z* to grow, and these cancers also depend on WNT transcriptional effectors.

We next examined whether these *UBE2Z*-dependent cancer lines bear hallmarks of WNT pathway activation. *UBE2Z*-dependent cell lines expressed the canonical WNT target genes *AXIN2*, *SP5*, and *LGR5* at higher levels than other lines in DepMap *(P* < 10^−7^, two-sided Mann–Whitney U test; **Fig. 5I**). Many *UBE2Z*-dependent cancer cell lines were colorectal carcinomas (**fig. S7B**), consistent with how WNT signaling often fuels the growth of this cancer type (*3, 103, 104*). Beyond colorectal carcinoma, cancer lines from other lineages also depended on *UBE2Z*; these co-required *CTNNB1* and exhibited elevated WNT target gene expression *(P* < 0.01 for each target gene; **fig. S7C-D**). This suggests a broader role for UBE2Z in WNT-dependent cancers.

### *APC*-mutant colorectal carcinoma depends on UBE2Z for growth and WNT signaling amplification

We hypothesized that certain WNT-dependent cancers depend on UBE2Z to amplify WNT signaling, and that *UBE2Z* depletion would be to their detriment. As a model, we focused on the colorectal carcinoma cell line C2BBe1, which harbors *APC* loss-of-function mutations (*106*) and whose growth is contingent on WNT pathway hyperactivation (**fig. S7A**). APC is a component of the destruction complex that represses β-catenin; *APC* loss-of-function mutations in ∼70-80% of colorectal carcinomas hyperactivate WNT signaling and fuel cancer growth (*3, 5–7, 103*). CRISPRi knockdown of either *UBA6* or *UBE2Z* in C2BBe1 cells impaired growth and expression of WNT target genes including *AXIN2*, *SP5*, and *MYC*, phenocopying knockdown of WNT transcriptional effector *CTNNB1* (**Fig. 5J-L**, **fig. S7E-H**). In fact, *UBE2Z* knockdown significantly reduced expression of 34 of 39 (87%) *CTNNB1*-dependent WNT target genes (**Fig. 5K-L**, **fig. S7G, table S4**), underscoring that the WNT transcriptional program broadly depends on *UBE2Z*.

In colorectal carcinoma cells, hyperactive WNT signaling sustains an intestinal stem- and progenitor-like cell state while restraining enterocyte differentiation (*104, 107*). Upon *UBA6*, *UBE2Z*, or *CTNNB1* depletion, C2BBe1 cells downregulated intestinal stem cell markers (*LGR5*, *SOX9*, and *CD44*) and proliferation markers (*PCNA* and *MYC*), while concomitantly elevating markers of differentiated enterocytes (**Fig. 5L-N, fig. S7I-J**). Taken together, C2BBe1 colorectal carcinoma cells depend on UBA6 and UBE2Z to maximize WNT signaling; disrupting this ubiquitin cascade attenuates WNT output, halts proliferation, and triggers differentiation toward an enterocyte-like state (**Fig. 5O**).

### UBA6–UBE2Z–UBR1/2 cascade counteracts cadherins to amplify WNT signaling

UBA6 and UBE2Z represent an E1–E2 pair (*45*), raising the question of what E3 ligase(s) they partner with to amplify WNT signaling. UBE2Z is known to associate with the N-degron pathway E3 ubiquitin ligases UBR1, UBR2, and UBR3 to target proteins for degradation based on the identity of their N-terminal residue (*45*). Destabilizing N-termini created by proteolytic cleavage, including fragments generated by separase and calpains, are ubiquitinated by UBR ligases and degraded by the proteasome (*108, 109*). CRISPRi knockdown of *UBR1*, and to a lesser extent *UBR2*, reduced WNT target gene expression, thereby phenocopying *UBE2Z* loss (**Fig. 6A**, **fig. S8A**). *UBR1* knockdown impaired primitive streak differentiation (**Fig. 5A**, **fig. S6A**), but had no additional effect in *UBE2Z*-/- cells, indicating action in a shared pathway (**fig. S8B**). The UBA6–UBE2Z–UBR1/2 ubiquitin cascade thus amplifies WNT signaling during primitive streak differentiation.

**Fig. 6.**
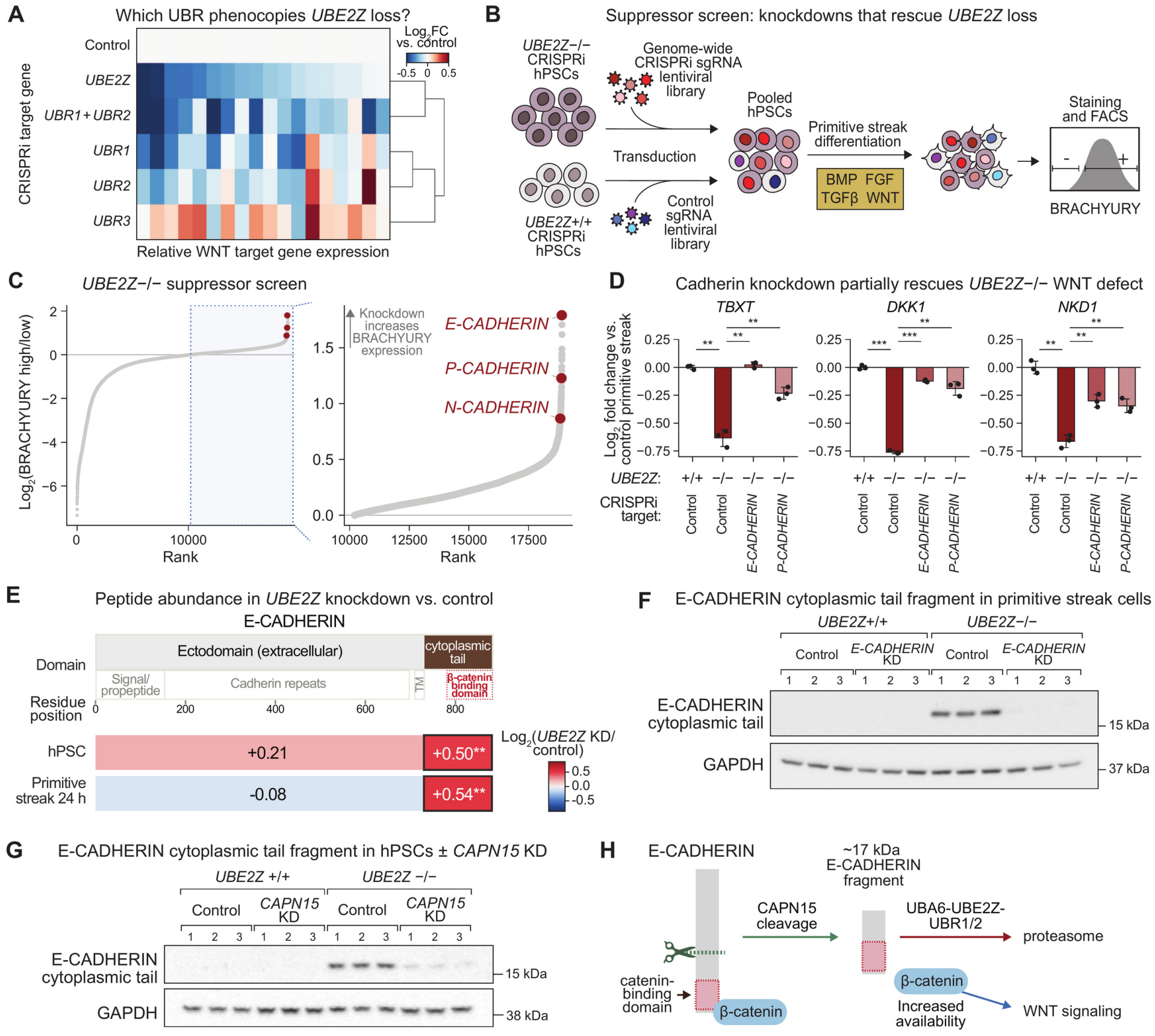
The UBA6–UBE2Z–UBR1/2 cascade is required for clearance of a CAPN15-generated E-CADHERIN fragment. (**A**) Transcriptional phenotypes of *UBR1*, *UBR2*, *UBR3*, and combined *UBR1* + *UBR2* knockdown compared with *UBE2Z* knockdown, measured by RNA-seq. Columns, WNT target genes downregulated upon *UBE2Z* knockdown; color, log2 fold change relative to non-targeting controls; rows hierarchically clustered. (**B**) Schematic of the genetic suppressor screen. *UBE2Z*⁻^/^⁻ and *UBE2Z*⁺^/^⁺ CRISPRi hPSCs were transduced with a genome-wide sgRNA library or control sgRNAs only, respectively, then differentiated toward primitive streak and sorted on BRACHYURY. (**C**) Genes ranked by phenotype in the *UBE2Z*⁻^/^⁻ suppressor screen. Positive values indicate knockdowns that increased BRACHYURY expression, i.e. that rescued the *UBE2Z*⁻^/^⁻ defect. Right, expanded view of the top-ranked genes. Red, cadherins. (**D**) WNT target gene expression at 24 h of primitive streak differentiation in *UBE2Z*⁻^/^⁻ cells with *E-CADHERIN* or *P-CADHERIN* knockdown by CRISPRi, measured by RNA-seq and plotted as log2 fold change relative to control *UBE2Z*⁺^/^⁺ primitive streak. Mean ± SD, n = 3 independent differentiations performed in parallel; two-sided Welch’s t-test on CPM values, Holm–Šídák-corrected within each gene across the three planned comparisons; **p < 0.01, ***p < 0.001. (**E**) E-CADHERIN peptide abundance in *UBE2Z*-knockdown relative to control cells, in hPSCs and at 24 h of primitive streak differentiation, measured by mass spectrometry and mapped onto the *E-CADHERIN* domain structure. Values, log2 fold change for peptides within the indicated region relative to non-targeting controls. Peptides from the cytoplasmic tail, but not the ectodomain, accumulate in both states. n = 3 replicates. **p < 0.01. (**F**) E-CADHERIN cytoplasmic tail fragment in *UBE2Z*⁺^/^⁺ and *UBE2Z*⁻^/^⁻ cells after 24 h of primitive streak differentiation, with either *E-CADHERIN* CRISPRi knockdown or non-targeting control. GAPDH, loading control. n = 3 biological replicates. (**G**) E-CADHERIN cytoplasmic tail fragment in *UBE2Z*⁺^/^⁺ and *UBE2Z*⁻^/^⁻ hPSCs, with either *CAPN15* CRISPRi knockdown or non-targeting control. GAPDH, loading control. n = 3 biological replicates. The equivalent experiment in primitive streak cells is shown in fig. S8H. (**H**) Model. CAPN15 cleaves E-CADHERIN to release a ∼17 kDa cytoplasmic tail fragment carrying the β-catenin-binding domain. The UBA6–UBE2Z–UBR1/2 cascade targets this fragment to the proteasome, increasing the availability of β-catenin to promote WNT signaling.

We hypothesized that this ubiquitin cascade amplifies WNT signaling by promoting the degradation of a WNT pathway repressor. To discover the underlying mechanism, we performed a genetic suppressor screen in *UBE2Z*-/- hPSCs to discover perturbations that rescue their defective primitive streak differentiation (**Fig. 6B**). Intriguingly, genetic suppressor screening revealed that CRISPRi knockdown of either *CDH1* (*E-CADHERIN*) or *CDH3* (*P-CADHERIN*) partly compensated for the loss of *UBE2Z* (**Fig. 6C**, **fig. S8B**). Deficient WNT target gene expression in *UBE2Z*-/- primitive streak was significantly rescued by *E-CADHERIN* or *P-CADHERIN* knockdown (**Fig. 6D**, **fig. S8C**). As a negative control, *E-CADHERIN* or *P-CADHERIN* knockdown did not enhance WNT target gene expression in *UBE2Z*+/+ primitive streak cells (**fig. S8D**). Cadherin depletion thus enhanced WNT signaling only in the absence of *UBE2Z*. In summary, UBE2Z amplifies WNT signaling at least in part by counteracting cadherins.

### UBA6–UBE2Z–UBR1/2 cascade is necessary to degrade cadherin intracellular fragments

The extracellular domains of cadherins mediate cell adhesion (*110*), whereas their intracellular domains bind to β-catenin and sequester it from the nucleus, thus dampening WNT signaling (*37–39*). We thus hypothesized that the UBE2Z ubiquitination cascade is necessary to degrade E-CADHERIN, liberating β-catenin to promote WNT signaling. Mass spectrometry of *UBE2Z*-deficient cells undergoing primitive streak differentiation revealed that peptides mapping to the intracellular tails of E-CADHERIN and P-CADHERIN—which contain β-catenin-binding domains (*111, 112*)—specifically accumulated, whereas ectodomain peptides were largely unchanged (**Fig. 6E**, **fig. S8E**). This suggests that UBE2Z is necessary to degrade a cytoplasmic fragment of E-CADHERIN, not full-length E-CADHERIN. Immunoblotting with an antibody against the E-CADHERIN intracellular tail confirmed that *UBE2Z*-deficient cells accumulated a discrete C-terminal intracellular E-CADHERIN fragment (**Fig. 6F**). This accumulation was post-transcriptional, as *E-CADHERIN* and *P-CADHERIN* mRNA levels were unchanged upon *UBE2Z* knockdown (**fig. S8F**). An E-CADHERIN fragment of the same size accumulated upon knockdown of either *UBE2Z* or *UBA6* in C2BBe1 colorectal carcinoma cells (**fig. S8G**). In summary, the UBE2Z cascade is required for clearance of the E-CADHERIN tail fragment in WNT-dependent cancers as well as during primitive streak differentiation.

### Calpain 15 is required to generate an E-cadherin intracellular fragment, whose subsequent clearance requires the UBA6–UBE2Z–UBR1/2 cascade

Because UBR E3 ligases recognize destabilizing N-termini generated by proteolytic cleavage, we asked which protease produces the E-CADHERIN tail fragment. Our genome-wide CRISPRi screen revealed that the calpain protease *CAPN15* promotes primitive streak differentiation (**Fig. 5A**, **fig. S6A**). CAPN15 has been reported to cleave E-CADHERIN to release a ∼17 kDa C-terminal intracellular fragment, matching the size of the fragment we observed (**Fig. 6F-G**, **fig. S8G-H**); the fragment’s subsequent fate remained unresolved (*113*). CRISPRi knockdown of *CAPN15* in *UBE2Z*-/- cells, where the fragment is stabilized, abolished the E-CADHERIN C-terminal fragment in hPSCs (**Fig. 6G**) and in differentiating primitive streak cells (**fig. S8H**). This confirms *CAPN15* is required to produce the E-CADHERIN intracellular fragment, which contains the β-catenin-binding domain.

*CAPN15* was required for primitive streak differentiation in wild-type hPSCs (**Fig. 5A**, **fig. S6A**), but its loss had no additional effect in *UBE2Z*-deficient hPSCs (**fig. S8B**). This places *UBE2Z* and *CAPN15* in a common pathway. Accordingly, *CAPN15* knockdown reduced WNT target gene expression, phenocopying *UBE2Z* loss (**fig. S8I**), as expected if blocking either step retains β-catenin in a cadherin-bound pool. Further supporting this model, *CAPN15* and *UBR1* ranked among the top codependencies of *UBE2Z* across DepMap cell lines (**Fig. 5H**). This provides genetic support, beyond primitive streak differentiation, for a pathway running from cadherin cleavage to degradation.

Together, these results suggest a new mode of WNT pathway regulation (**Fig. 6H**). CAPN15 is necessary to cleave E-CADHERIN, producing a cytoplasmic fragment whose clearance requires the UBA6–UBE2Z–UBR1/2 cascade. A protease and ubiquitin cascade thus cooperate to remove β-catenin-binding cadherin tails from the cell, thereby liberating β-catenin to amplify WNT signaling. More broadly, this example illustrates how genome-wide screening can reconstruct a pathway, from protease to ubiquitin cascade to substrate, with each step nominated by unbiased perturbation rather than prior hypothesis.

## Discussion

Here we systematically explore the mechanisms of the first lineage decision during gastrulation, which enables the subsequent formation of all organs. Our screens nominate numerous regulators of gastrulation and reveal the underlying logic used to drive these rapid changes. Ectoderm differentiation entails multi-layered suppression of the pluripotency transcription factor NANOG to specify the “default” developmental fate. Conversely, primitive streak differentiation depends on a previously unrecognized means to amplify WNT signaling. *APC*-mutant colorectal carcinoma likewise depends on this UBA6–UBE2Z–UBR1/2 cascade, which represents a potential vulnerability for the ∼70-80% of colorectal carcinomas that carry *APC* mutations (*5*).

### Ectoderm differentiation entails multi-layered dismantlement of pluripotency

The intracellular mechanisms that specify ectoderm, the “default” developmental fate (*14–17*), in the absence of extracellular signaling have remained largely mysterious (*34*). NANOG blocks ectoderm formation (*56–58*), emphasizing the importance of its elimination to bring about ectoderm identity. NANOG clearance during ectoderm specification is not entrusted to any single regulatory mechanism. Rather, it is accomplished by the simultaneous SPOP-CUL3 proteasomal degradation, m^6^A-mediated mRNA decay, and SMAD4-dependent transcriptional repression. Why does NANOG elimination require multiple parallel strategies? First, timing. Over 90% of cells lose NANOG within 12 hours of ectoderm induction, and any individual mechanism may be insufficient to eliminate an abundant transcription factor fast enough on its own. Second, developmental robustness. Multiple redundant mechanisms are often brought into play to accomplish the same developmental task; this may have conferred robustness to survive evolutionary bottlenecks (*114*).

Intriguingly, we found that SMAD4 was critical for ectoderm specification, despite TGFβ and BMP *inhibition*. This was initially surprising, given SMAD4’s classical role in mediating TGFβ and BMP pathway *activation* (*50, 51*). Together with past results (*80, 81, 90–92*), the following model emerges: in the TGFβ and BMP “off” state, SMAD4 represses *NANOG* transcription, and TGFβ signaling relieves this SMAD4-mediated repression. This is evocative of repressor-to-activator switches seen in other developmental signaling pathways, such as WNT (*36*). Our discovery that SMAD4 is critical for ectoderm specification may help resolve a longstanding riddle in developmental biology. While SMAD4 is canonically associated with TGFβ and BMP activation, mouse knockout studies in fact found that it is critical for ectoderm development in the head region (*77, 94*), where TGFβ and BMP are instead inhibited (*14–17*). Our data provide a mechanistic explanation for this longstanding curiosity.

### A new mode of WNT pathway regulation in differentiation and cancer

WNT is one of the most thoroughly studied developmental signaling pathways (*3, 35, 36*), yet we discovered a hitherto-unknown role for the UBA6-UBE2Z-UBR1/2 ubiquitin cascade in amplifying WNT signaling. Two brakes restrain β-catenin: the cytoplasmic destruction complex (*3, 35, 36*) and intracellular tails of cadherin proteins near the plasma membrane (*37–39*). Relieving these inhibitory mechanisms is critical to activate the WNT pathway. We discovered that CAPN15 is necessary to cleave E-CADHERIN and that the UBA6–UBE2Z–UBR1/2 cascade is required for clearance of the resulting intracellular fragment. Clearance of these inhibitory cadherin tails maximizes WNT signaling. The UBA6–UBE2Z pair has been reported to act on a handful of substrates (*45, 98, 115*), but its biological roles have remained largely opaque. Here we identify one of them: amplification of WNT signaling, through clearance of inhibitory cadherin fragments.

Two components of our proposed protease-ubiquitin ligase pathway, *CAPN15* and *UBR1*, are mutated in congenital syndromes with overlapping complex clinical features: Oculogastrointestinal Neurodevelopmental Syndrome and Johanson–Blizzard Syndrome, respectively (*116–119*). This clinical overlap prompted the proposal that the two enzymes act in a shared pathway, with CAPN15 cleaving proteins to generate destabilizing N-termini that UBR1 recognizes and targets for degradation (*120*). Despite efforts to identify such substrates, direct evidence has been lacking (*120*). Here we identify one: *CAPN15* is required for cleavage of E-CADHERIN (*113*), and the UBA6–UBE2Z–UBR1/2 ubiquitination cascade is required for degradation of the resulting E-CADHERIN intracellular fragment — to our knowledge, the first substrate whose generation depends on *CAPN15* and whose clearance depends on UBR-family E3 ligases. Whether clearance of such substrates contributes to the shared features of the two deficiencies remains to be determined.

UBE2Z amplified WNT signaling in two different contexts: primitive streak differentiation and *APC*-mutant colorectal carcinoma cells. Loss of *UBE2Z* in these cancers dampened the expression of WNT target genes and intestinal stem cell genes, decreased proliferation, and drove differentiation towards an enterocyte-like state. It is surprising that *APC*-mutant cancers still depend on UBE2Z, because APC loss is thought to inevitably lead to nuclear β-catenin (*3, 6, 7*). Nevertheless, this ubiquitin ligase–cadherin module apparently operates in parallel to the destruction complex.

While we focused on C2BBe1 as an exemplar, inspection of the Cancer Dependency Map (*105*) suggests that *UBE2Z* is a hitherto-overlooked vulnerability across a number of WNT-addicted cancer cell lines spanning different tissues. UBE2Z is selectively required for certain cancer cell lines to grow, but is dispensable in the vast majority. Therapeutically targeting β-catenin has historically proven challenging (*8, 46*). Inhibiting the UBA6–UBE2Z–UBR1/2 ubiquitin cascade therefore provides an opportunity to target a subset of WNT-addicted cancers. Indeed, small molecules have been developed to inhibit the activity of various E2 ubiquitin-conjugating enzymes (*121–123*), raising the possibility that it may one day be possible to pharmacologically inhibit UBE2Z.

## Supporting information

Supplementary Table 1. Genome-wide screen phenotypes

Supplementary Table 2. cNMF gene expression program spectra

Supplementary Table 3. Suppressor screen phenotypes

Supplementary Table 4. WNT target gene sets

Supplementary Table 5. Oligonucleotide sequences

Supplementary Table 6. FACS validation sublibraries

Supplementary Table 7. Perturb-seq sublibraries

## Acknowledgments

We thank Z. Levine, J.J. Hu, L.W. Koblan, B.A. Schulman, H. Greenfeld, A. Warmflash, P. Reddien, I. Cheeseman, W. Talbot, L. Bintu, and R. Nusse for reagents, advice, and technical assistance. We thank P. Autissier, A. Rathee, and K. Goto-Hardy from the Whitehead Institute Flow Cytometry Core Facility for FACS assistance. We also thank the Thermo Fisher Center for Multiplexed Proteomics (TCMP) at Harvard Medical School for proteomics support and the Broad Institute Klarman Cell Observatory for sequencing support. We thank the Broad Institute Genomics Platform for Ultima sequencing, and Ultima Genomics for providing sequencing reagents and computational support. V. Park, L. Ou, A. McCarty, C. Carswell-Crumpton, L. Heneghan, the Stanford Institute for Stem Cell Biology & Regenerative Medicine, and the Stanford Stem Cell FACS Core Facility provided infrastructure support. The authors used AI models from OpenAI and Anthropic to generate code and to proofread the manuscript. The authors reviewed and edited AI model outputs and take full responsibility for the content of the article.

## Funding

Howard Hughes Medical Institute (JSW) Ludwig Center at MIT (JSW)

National Institutes of Health Center of Excellence in Genomic Science grant RM1HG009490 (JSW)

National Institutes of Health Director’s Early Independence Award DP5OD024558 (KML)

National Institutes of Health grant R01AG011085 (JWH) National Institutes of Health grant K99GM154111 (KLH) National Institutes of Health grant R35GM156406 (JAP) National Institutes of Health grant F32GM150241 (J Joung) National Institutes of Health grant K99GM166795 (J Joung)

Stanford Ludwig Center for Cancer Stem Cell Research and Medicine (KML) Anonymous family (KML)

Fickel family (KML) Gilbert family (KML)

Stanford Maternal and Child Health Research Institute Postdoctoral Fellowship (YQ) Stanford Medicine Dean’s Postdoctoral Fellowship (YQ)

Harvard Society of Fellows (RAS)

David and Lucile Packard Foundation Packard Fellowship for Science and Engineering (KML)

Pew Charitable Trusts Pew Scholars Program in the Biomedical Sciences (KML) Human Frontier Science Program Young Investigator grant RGY0069/2019 (KML) Baxter Foundation Faculty Scholar Program (KML)

Anthony DiGenova Endowed Faculty Scholar Fund (KML)

## Author contributions

Conceptualization: KS, YQ, RAS, KML, JSW Methodology: KS, YQ, KML, JSW

Investigation: KS, YQ, RAS, J Joung, J Jiang, GM, DK, KLH, JAP, JWH Formal analysis: KS, YQ, DK

Resources: KCG Visualization: KS, YQ

Funding acquisition: KML, JSW

Project administration: KS, YQ, KML, JSW Supervision: KML, JSW

Writing – original draft: KS, YQ, KML, JSW

Writing – review & editing: KS, YQ, RAS, J Joung, J Jiang, GM, DK, KLH, JAP, JWH, KCG, KML, JSW

## Data, code, and materials availability

Single-cell RNA-seq, bulk RNA-seq, CRISPRi screening, CUT&RUN, and mass spectrometry proteomics data will be made publicly available at the time of publication. Processed genome-wide CRISPRi screen phenotype scores are provided in table S1. All original code will be made publicly available at the time of publication. All unique reagents generated in this study are available from the corresponding authors without restriction under a completed Materials Transfer Agreement. Cell lines derived from H1 (WA01) human embryonic stem cells are distributed under the terms of the WiCell Research Institute Material Transfer Agreement, and recipients must hold a current WiCell agreement for H1. All other data needed to evaluate the conclusions in the paper are present in the paper or the supplementary materials. Any additional information required to reanalyze the data reported in this paper is available from the corresponding authors upon request.

## Supplementary Materials

Materials and Methods Figs. S1 to S8

Tables S1 to S8

References (*124–143*)

## Materials and Methods

### Cell culture and cell line generation

#### Cell culture

Human pluripotent stem cells H1 (WA01, male; WiCell) and RUES2 (female; Rockefeller University) were propagated in monolayer culture in mTeSR Plus supplemented with 1% v/v penicillin-streptomycin, on plates pre-coated with UltiMatrix or Geltrex basement membrane matrix diluted between 1:100 to 1:500 in DMEM/F12, coated for at least 1 h at 37°C. Medium was changed every other day. Partially confluent cultures were passaged by treatment with Versene for 7 min at room temperature, after which cells were manually scraped into clumps and seeded onto freshly coated plates; no ROCK inhibitor was used during clump passaging. For expansion beyond 10 cm plates, and for lentiviral transduction, cells were dissociated into single cells with Accutase and replated on UltiMatrix- or Geltrex-coated plates in mTeSR Plus containing 10 μM Y-27632. Cells were differentiated on plates coated with Geltrex diluted 1:500 in DMEM/F12.

C2BBe1 cells (CRL-2102, male; ATCC) were grown in DMEM + GlutaMAX supplemented with 10% FBS, 0.01 mg/mL human transferrin, and 1% v/v penicillin-streptomycin.

HEK293T/C17 cells (CRL-11268, female; ATCC) were used for generation of lentivirus and grown in DMEM + GlutaMAX supplemented with 10% FBS and 1% v/v penicillin-streptomycin. For lentivirus production, cells were seeded onto plates pre-coated with 0.01% poly-D-lysine and co-transfected at 80–90% confluence with transfer plasmids and third-generation standard packaging vectors using FuGENE 6 Transfection Reagent in Opti-MEM. Medium was exchanged for Opti-MEM 16–20 h after transfection, and viral supernatant was collected 24 h later.

### Cell line generation

*CRISPRi H1 hPSCs.* ZIM3-dCas9 CRISPRi machinery was introduced into H1 hPSCs by plasmid transfection. Briefly, a modified version of pX458 (Addgene #48138) containing Cas9 nuclease and an sgRNA targeting AAVS1 was transfected alongside a plasmid bearing CAG-ZIM3-dCas9-2A-mCherry flanked by AAVS1-targeting homology arms, and a plasmid expressing Bcl-xL, an apoptosis inhibitor. The transfection was conducted with Lipofectamine Stem and followed the manufacturer’s instructions. One week after transfection, single cells were sorted into a 96-well plate containing media supplemented with CloneR (StemCell Technologies), and then clones were expanded with media changes every other day. ∼12 days after sorting, clones with good morphology were singularized with Accutase and frozen; simultaneously, pellets were collected for DNA extraction. Clones were genotyped with primers that flanked the integration boundaries, then genetically-correct clones were thawed, expanded, and karyotyped (Cell Line Genetics). A karyotypically normal clone with standard morphology was then selected.

*CRISPRi C2BBe1 cells.* C2BBe1 cells were transfected with a piggyBac plasmid encoding CAG-dCas9-XTEN-Kox1 KRAB, a piggyBac transposase plasmid, and a Bcl-xL expressing plasmid, using FuGENE 6 according to the manufacturer’s instructions. mCherry-positive cells were single-cell sorted by FACS and expanded. Clones were screened functionally for CRISPRi activity by knockdown efficiency of the surface marker B2M, and one clone was selected for subsequent experiments.

*UBE2Z^-/-^ CRISPRi H1 hPSCs. UBE2Z* was disrupted in CRISPRi H1 hPSCs using an sgRNA with protospacer sequence 5′-CTGGATAGAGATGAGCACTG-3′ (a 5′ G was appended for U6-driven transcription), cloned into the BsmBI sites of lentiCRISPRv2 (Addgene #52961). Cells were co-transfected with this plasmid and a Bcl-xL expression plasmid using FuGENE 6, selected with puromycin (1 µg/ml) for 48 h beginning the day after transfection, and subsequently expanded in mTeSR Plus. Single cells were sorted into 96-well plates in medium supplemented with CloneR (STEMCELL Technologies), and clones were expanded and screened for loss of UBE2Z protein by western blot. Two independent clones were selected.

### Primitive streak and definitive ectoderm differentiation

All differentiation was performed in defined, serum-free Chemically Defined Medium 2 (CDM2), prepared as described previously(*21, 40*) 50% IMDM + GlutaMAX, 50% F12 + GlutaMAX, 1 mg/mL polyvinyl alcohol, 1% v/v chemically defined lipid concentrate, 450 µM 1-thioglycerol, 0.7 µg/mL recombinant human insulin, 15 µg/mL human transferrin, and 1% v/v penicillin-streptomycin. Polyvinyl alcohol was dissolved by gentle warming and magnetic stirring, and the medium was sterile-filtered through a 0.22 µm filter. hPSCs were seeded 24 h prior to differentiation by dissociation into single cells using Accutase and plated at ∼40,000 cells/cm^2^ onto Geltrex-coated plates in mTeSR Plus supplemented with 10 µM Y-27632. To initiate differentiation, cells were briefly washed with DMEM/F12 to remove all traces of mTeSR Plus and ROCK inhibitor, and medium was replaced with CDM2 containing the appropriate supplements. Primitive streak differentiation was induced with Activin A (30 ng/mL), BMP4 (40 ng/mL), CHIR99021 (6 µM), and FGF2 (20 ng/mL), following a previously described protocol except that no PI3K inhibitor was used. Definitive ectoderm differentiation was induced with Wnt-C59 (1 µM), A83-01 (1 µM), trametinib (250 nM), and LDN193189 (100 nM). Cells were collected at the indicated times after addition of differentiation medium.

### Intracellular staining & flow cytometry

Cells in single-cell suspension were fixed and permeabilized using BD Cytofix/Cytoperm Fixation/Permeabilization Kit (BD), according to the manufacturer’s instructions. Permeabilized cells were incubated in 1X Perm/Wash buffer containing the antibody targeting the marker of interest diluted as described in table S8, for 30 min at room temperature in the dark. Cells were then washed twice (800 × g, 5 min) in 1× BD Perm/Wash and resuspended in staining buffer, then immediately analyzed or sorted.

### Bulk RNA-seq

Cells cultured in 12-well plates were washed once with PBS, then lysed directly by adding 80µL of X DNA/RNA Shield (Zymo Research). Lysate was pipette to ensure coverage of the well, then transferred to a PCR tube and vortexed for 30 seconds to reduce viscosity by shearing genomic DNA. Lysates were shipped at ambient temperature to Plasmidsaurus for RNA extraction, library preparation, sequencing, and analysis. At Plasmidsaurus, libraries were prepared for 3′ end counting. Poly-A mRNA was captured and reverse-transcribed using an oligo-dT primer carrying the sample barcode, a unique molecular identifier (UMI), and Read 1 sequences, followed by second-strand synthesis, tagmentation, and library indexing and amplification. Libraries were sequenced on Illumina NovaSeq instruments. UMIs were used to remove PCR duplicates so that read counts reflect unique transcripts.

### Cloning of sgRNAs and sgRNA libraries

#### Individual sgRNA cloning

Individual sgRNAs for arrayed experiments were cloned by annealing and ligation into pJR104. The sgRNA backbone vector pJR104 was digested with BstXI and BlpI, run and cut from an agarose gel, and gel-purified (Zymoclean Gel DNA Recovery Kit, Zymo). Complementary oligonucleotides encoding each protospacer, flanked by 5′ overhangs complementary to the BstXI- and BlpI-digested backbone (top oligo, 5′-TTG-[protospacer]-GTTTAAGAGC-3′; bottom oligo, 5′-TTAGCTCTTAAAC-[reverse complement of protospacer]-CAACAAG-3′), were annealed by heating to 95 °C for 5 min (50 µL reactions containing 1 µL each of 100 µM top and bottom oligo, 25 µL 2× IDT Duplex Buffer, and 23 µL ddH₂O) and cooled to room temperature on the bench. The annealed oligos were then diluted 1:20 in water. Annealed oligos were ligated into 20 ng of purified backbone with T4 DNA ligase for 1–4 h at room temperature. Ligations were transformed into Stellar Competent Cells (Takara). Transformants were plated on LB agar plates containing carbenicillin (100 µg/mL), and single colonies were picked the following day. Individual sgRNAs were then sequence verified from colonies, then prepared by miniprep. Protospacer sequences are given in table S5.

### Dual sgRNA cloning

Dual sgRNA constructs were cloned into the sgRNA expression vector pJR104. pJR104 was linearized by digestion with BstXI and BlpI (New England Biolabs) and the linearized backbone was gel-purified from a 1% agarose gel (Zymoclean Gel DNA Recovery Kit, Zymo). eBlocks Gene Fragments (Integrated DNA Technologies) were synthesized containing, in order, the first protospacer, a human U6 promoter, and the second protospacer, flanked by 5′ and 3′ homology arms corresponding to the BstXI- and BlpI-digested ends of pJR104 (eBlock sequences in table S5). Dual sgRNA vectors were assembled using NEBuilder HiFi DNA Assembly Master Mix (New England Biolabs) according to the manufacturer’s instructions. Assembly reactions were transformed into Stellar Competent Cells (Takara) and plated on LB agar plates containing carbenicillin (100 µg/mL). Colonies were picked, sequence verified, and prepared by mini-prep.

### Sublibrary cloning

sgRNA sublibraries were generated using synthesized as pooled oligos (Agilent), and cloned individually into sgRNA expression vector pJR104. Each sublibrary carried a unique adapter sequences flanking the guide, allowing the pools to be synthesized together and amplified independently. Sublibraries were generated first for validation of the differentiation screen by FACS-based phenotyping (an hPSC sublibrary, a primitive streak sublibrary, an ectoderm sublibrary, and a sublibrary of control guides spiked into each). Additional sublibraries were constructed for Perturb-seq, one for primitive streak and one for ectoderm candidate regulators. Elements in the FACS-based validation and Perturb-seq sublibraries are listed in table S6 and table S7, respectively. pJR104 was linearized in 100 µL reactions containing 5 µg plasmid, 1 µL BlpI (NEB), 1 µL BstXI (NEB) and 10 µL 10× NEB Buffer 2.1 at 37 °C for 1 hour. Digested vector was resolved on a 0.8 % agarose gel, and DNA recovered with the Zymoclean Gel DNA Recovery Kit (Zymo). Oligo pools were resuspended to 33 ng/µL and each sublibrary was amplified selectively from the synthesis pool using its matched adapter primer pair. Reactions (50 µL) contained 25 µL NEBNext Ultra II Q5 2× master mix, 0.125 µL of each 100 µM adapter primer, ∼0.8 µL template pool and water to volume. Eight reactions per sublibrary were cycled at 98 °C for 3 min; 15 cycles of 98 °C 10 s, 57 °C 10 s, 72 °C 25 s; 72 °C for 2 min, then held at 4 °C, and pooled (425 µL). Pooled PCR was purified on the Qiagen MinElute Reaction Cleanup Kit (28204) using one column per 100 µL of pooled reaction, with 4 volumes Buffer PB and 1/100 volume 3 M NaOAc, two 750 µL PE washes, a 2 min dry spin at maximum speed, and elution in 20 µL EB pre-warmed to 70 °C. Purified amplicon was digested (1µg/sublibrary) with BlpI and BstXI in 30 µL for 2–6 h at 37 °C, releasing a 40 bp insert. Digests were run on a 10 % TBE gel (Invitrogen), and the 40 bp band was excised and recovered. The excised band was crushed through a needle-pierced 0.5 mL nonstick tube (>20,000 × g, 3 min), and the eluate purified with a ssDNA/oligo clean-up kit (Zymo) and quantified by Qubit HS. Each sublibrary was ligated in 20 µL reactions with 500 ng digested vector and insert at 1:1 and 2:1 insert:vector molar ratios with T4 DNA ligase. Ligations were purified (Zymo DNA Clean & Concentrator) and electroporated into MegaX DH10B T1R cells (Invitrogen). Cells were recovered for 1 h at 37 °C and expanded in carbenicillin-containing LB; dilution plates were used to confirm transformation efficiency sufficient for full library coverage.

### Genome-wide CRISPRi screening

#### Transduction and selection

CRISPRi H1 hPSCs were expanded on Cultrex UltiMatrix–coated plates in mTeSR Plus with 1% penicillin/streptomycin. Cells were dissociated with Accutase as described above before transduced. Genome-wide sgRNA lentivirus was added to 18 mL mTeSR Plus supplemented with Y-27632 (10 μM) per plate, across 45 plates. Cells were plated (8 × 10^6^ cells per plate) into the lentivirus containing media as the means of transduction. The medium was changed 24 h after transduction. Cells containing sgRNAs were selected for by supplementing mTeSR Plus with puromycin (3 µg/mL) for 3 days of culture. A plate was dissociated at the time of selection initiation to determine transduction efficiency of 39.2% BFP-positive cells, as measured flow cytometry. After selection, the screen population was 85% BFP-positive.

### Differentiation and sample collection

Cells were dissociated 6 days after transduction with Accutase 24 h prior to differentiation and seeded at a density of 4 × 10^4^ cells/cm^2^ onto Geltrex-coated 15-cm plates containing 18mL of mTeSR Plus supplemented with Y-27632 (10 μM). For each sample point (hPSCs; primitive streak at 12 h, 18 h, 24 h; and ectoderm at 6 h, 12 h, 18 h, and 24 h), 18 plates of modified cells were plated. The following day, cells were washed with 15 mL DMEM/F12 per plate, followed by the addition of 18 mL of CDM2-based differentiation medium per plate. Differentiation media was prepared as described above. Cells were harvested at each sample point with Accutase and cryopreserved in CryoStor CS10 pending staining and sorting. Across all samples, 2.3 × 10^9^ cells were collected, corresponding to ∼1,000 cells per sgRNA at each sorted timepoint.

### Intracellular staining of screen samples

High-coverage genome-wide screen samples were stained and FAC sorted to appraise expression of marker genes NANOG and BRACHYURY during ectoderm and primitive streak differentiation Cells cryopreserved in CryoStor CS10 were thawed at 37 °C, then immediately processed. Thawed cells were diluted 1:3 in azide- and protein-free PBS, then washed twice in azide- and protein-free PBS (300 × g, 10 min, room temperature). To ultimately exclude dead cells and debris from the sorted samples, cells were resuspended at 1 × 10^6^ cells/mL in PBS containing viability dye (1 µL reconstituted LIVE/DEAD Fixable Near-IR Dead Cell Stain per 4 mL PBS) for 30 min at 4 °C in the dark. After incubation, cells were washed once (300 × g, 10 min, room temperature) with staining buffer (DPBS without Mg²⁺ or Ca²⁺, 1% FBS, 0.09% w/v sodium azide, pH 7.4–7.6). Cells were subsequently fixed and permeabilized using the using BD Cytofix/Cytoperm Fixation/Permeabilization Kit (BD) according to manufacturer’s instructions. Briefly, cells were fixed and permeabilized in BD Cytofix/Cytoperm solution at a concentration of 1 × 10^6^ cells/mL for 20 min at 4 °C. Cells were pelleted (800 × g, 5 min), then washed twice in 1× BD Perm/Wash buffer at 5 × 10^6^ cells/mL (800 × g, 5 min). Next, cells were resuspended in 1× BD Perm/Wash buffer containing antibodies targeting either anti-NANOG PE-conjugated (1:10) and anti-SOX2 AF488-conjugated (1:500) for ectoderm and pluripotency screen samples or anti-BRACHYURY AF488-conjugated antibody (3:100) antibody for primitive streak samples and incubated for 30 minutes at room temperature in the dark. Cells were subsequently washed an additional two times 800 × g, 5 min) in 1× BD Perm/Wash buffer and ultimately resuspended in staining buffer. Cells were immediately sorted.

### Fluorescence-activated cell sorting of stained cells

To isolate high and low maker gene expressing cells, cells were sorted on a BD FACSAria IIu SORP cell sorter (BD Biosciences) at the Whitehead Institute Flow Cytometry Core Facility. Cells were initially gated on FSC-A/SSC-A to exclude debris, and subsequently on FSC-A/FSC-H to ensure sorting of only singlets. Sorting was subsequently gated to exclude the viability dye which marks debris and dead cells. Heat killed hPSCs (65 °C, 5 min) were used to determine the threshold for the viability-dye channel. The screen sample evaluating pluripotency (perturbed cells maintained in mTeSR), was sorted on NANOG-PE into bins of the bottom 10% and top 30%. Primitive streak samples at 12 h and 18 h of induction were sorted on BRACHYURY-AF488 into the bottom and top 15%, and the 24 h sample was sorted into the bottom 5% and top 30%. Ectoderm samples at 6 h, 12 h and 18 h of induction were sorted on NANOG-PE into the bottom and top 15%, and the 24 h ectoderm sample was sorted into the bottom 30% and top 5%. UltraComp eBeads were incubated with each antibody independently according to manufacturer’s instructions and used for compensation. Additionally, heat-killed wild-type hPSCs stained with Fixable Near-IR Dead Cell Stain were used as compensation controls in the relevant channel. Cells were sorted into collection tubes pre-coated with 20% FBS, coated for 2 h to overnight at 4 °C. *Genomic DNA extraction* Genomic DNA extraction was performed from the fixed, sorted cells in 96 well plates. Sorted cells were resuspended at 1 × 10^6^ cells in 100 µL lysis buffer (1% SDS, 10 mM EDTA, 50 mM Tris-HCl pH 8.1) per well. Cells were incubated at 65 °C for 10 min, then cooled to 37 °C and treated with 2 µL per well of RNase cocktail (AM2286) for 30 min at 37 °C. Next, 10 µL Proteinase K (P8107S) was added to each well, and cells were digested for 2 h at 37°C followed by 20 min at 95 °C to reverse crosslinks. The genomic DNA was then purified using 0.7× SPRI beads. After 5 minutes of sample incubation with SPRI, the beads were washed three times in 70% ethanol using a magnetic separator, then air-dried, and eluted in 55 µL 10 mM Tris-HCl pH 8.0.

### sgRNA amplification

To determine the sgRNA identities present within each sorted population, sgRNA sequences were amplified from each sample for sequencing. Each PCR reaction was performed using 4 µg of extracted genomic DNA per 100 µL reaction in addition to NEBNext Ultra II Q5 Master Mix (50 µL), a common forward primer (1 µL) and a sample-specific index primer (1 µL). PCR reactions were conducted for all genome DNA recovered for each sample using the following cycling conditions: 98 °C for 30 s; 24 cycles of 98 °C for 10 s and 65 °C for 75 s; 65 °C for 5 min; hold at 4 °C. After amplification, reactions were pooled within each sample, and 200 µL of the pooled PCRs were purified by double-sided SPRI. Reactions were incubated with 0.65× SPRI. After 5 minutes, the beads were immobilized using a magnetic strip and the supernatant was kept and moved to a clean tube. SPRI was then added at 1x and the captured amplicon was eluted in 40 µL elution buffer.

### Validation sublibrary screening

To confirm phenotypes from the genome-wide screen, the screening process was repeated using an sgRNA sublibrary targeting top scoring regulators of differentiation. The sublibrary experimental workflow followed the CRISPRi genome-wide screens exactly. Validation sublibrary screen samples were collected for hPSCs maintained in mTeSR, ectoderm induced cells (12 h, 18 h, and 24 h), and primitive streak induced cells (12 h, 18 h, and 24 h).

### Perturb-seq

#### Library design and transduction

Two separate sgRNA sublibraries were constructed, targeting genes prioritized from the genome-wide CRISPRi screens: a primitive streak sublibrary (390 sgRNAs) and a definitive ectoderm sublibrary (260 sgRNAs), each containing two independent sgRNAs per target gene together as well as non-targeting control sgRNAs. Lentivirus for each sublibrary was titered in CRISPRi hPSCs by flow cytometry for vector-encoded GFP, and the volume giving ∼10% marker-positive cells was used for the screen to achieve a multiplicity of infection of ∼0.1, such that most transduced cells received a single sgRNA. CRISPRi hPSCs were transduced at ∼9 × 10^6^ cells per 15 cm dish, providing a library coverage of >1,000 cells per sgRNA.

### Selection, recovery, and differentiation

Medium was changed 24 h after transduction. Beginning 48 h after transduction, transduced cells were selected with puromycin at 1 µg/mL for two days and 2 µg/mL for one day, then allowed to recover in mTeSR Plus without puromycin for two days. Cells were then replated onto Geltrex-coated 10 cm dishes at 60,000 cells/cm² in mTeSR Plus supplemented with ROCK inhibitor and allowed to adhere for 24 h. Differentiation was initiated as described above, with primitive streak induced by Activin A (30 ng/mL), BMP4 (40 ng/mL), CHIR99021 (6 µM), and FGF2 (20 ng/mL), and definitive ectoderm induced by Wnt-C59 (1 µM), A83-01 (1 µM), trametinib (250 nM), and LDN193189 (100 nM), each in CDM2. Undifferentiated hPSCs were collected immediately before the addition of differentiation medium, and differentiated cells were collected after 24 h.

### Single-cell capture and library preparation

At collection, cells were washed with PBS, dissociated with Accutase for 10 min at 37°C, and centrifuged at 300 × g for 5 min. Cells were resuspended in PBS containing 0.04% BSA, counted, and sorted by FACS to isolate single, viable cells. Sorted cells were centrifuged and resuspended at ∼1,200 cells/µL. Single-cell suspensions were loaded onto the Chromium Next GEM Single Cell 5′ HT Kit v2 (10x Genomics) at 66,000 cells per lane, across 16 lanes in total: four lanes each for undifferentiated hPSCs from each sublibrary, four lanes for 24 h primitive streak, and four lanes for 24 h definitive ectoderm. To capture sgRNA identity, a custom sgRNA-specific reverse transcription primer (oKS737; table S5) was spiked into the reverse transcription master mix at 10 pmol per lane. cDNA was amplified for 11 cycles, after which gene expression (GEX) and guide barcode (GBC) fractions were separated by size selection. GEX libraries were constructed according to the manufacturer’s instructions with 12 cycles of sample index PCR. GBC libraries were amplified for 16 cycles of index PCR using custom indexing primers (table S5). Library size distributions were assessed on an Agilent Bioanalyzer, and libraries were quantified before pooling.

### Sequencing

Libraries were sequenced using Ultima Genomics at the Broad Institute Genomics Platform, targeting 20,000 reads per cell for GEX libraries and 5,000 reads per cell for GBC libraries.

### Single-cell timecourse of differentiation

To appraise normal differentiation to ectoderm and primitive streak, wild-type H1 hPSCs were differentiated and sampled over time by single-cell RNA-sequencing. hPSCs were exposed to primitive streak or ectoderm induction media, as described above, and sampled at 6, 12, 18 and 24 h of differentiation. A sample of un-differentiated hPSCs was also collected in parallel. hPSC plating and differentiation was staggered over time so that all samples would be ready for single-cell RNA-seq collection at once. Cells were then washed with PBS, dissociated with Accutase for 5 min at 37°C, and resuspended in PBS containing 0.04% BSA. Each sample was labeled with a sample-specific Cell Multiplexing Oligos (3′ CellPlex Kit, 10x Genomics; one CMO per sample) for 5 min at room temperature, then washed in chilled PBS containing 1% BSA and kept at 4°C going forward. Labeled cells were sorted by FACS to isolate single cells, counted, and pooled at a 1:1 ratio across samples to a final concentration of ∼1,000 cells/µL. Pooled cells were loaded onto the Chromium Next GEM Single Cell 3′ Kit v3.1 (Dual Index) with Feature Barcode technology for Cell Multiplexing (10x Genomics), and gene expression and cell multiplexing libraries were prepared according to the manufacturer’s instructions (CG000388 Rev C). Library size distributions were assessed on an Agilent Bioanalyzer. Gene expression and multiplexing libraries were pooled at an 8:1 ratio and sequenced on an Illumina NextSeq 2000.

### Quantitative PCR (qPCR)

#### TaqMan-based qPCR

Unless otherwise stated, RNA extraction, reverse transcription and TaqMan-based quantitative PCR were performed as previously described(*124*). Cells carrying non-targeting sgRNAs were used as controls throughout, except where comparisons were made between UBE2Z^+/+^ and UBE2Z^-/-^ genotypes. Transcript levels were normalized to GAPDH and expressed relative to control cells using the 2^−ΔΔCt method.

### SYBR Green-based qPCR

SYBR Green-based qPCR was used for the experiments shown in Figs. 4 and 5 and Figs. S5 and S6. Total RNA was extracted using the RNeasy Plus Mini Kit (Qiagen) according to the manufacturer’s instructions. RNA was reverse transcribed into cDNA using the High-Capacity cDNA Reverse Transcription Kit (Applied Biosystems). qPCR was performed using the SensiFAST SYBR Lo-ROX Kit (Meridian Bioscience) using the primers listed in table S5. Cycling conditions were: initial denaturation at 95 °C for 2 min, followed by 40 cycles of 95 °C for 5 s, 60 °C for 10 s and 72 °C for 30 s, with fluorescence acquired at the end of each extension step. A melt curved was subsequently generated to confirm a single amplification product. qPCR performed on a QuantStudio 5 Real-Time PCR System (Applied Biosystems). Expression levels were normalized to YWHAZ and described relative to the relevant biological control using the 2^−ΔΔCt method.

### Western blotting

Cells were counted and pelleted (≥5 × 10^5^ cells per sample), washed in 1× PBS, and lysed in buffer containing 50 mM HEPES-KOH pH 7.5, 200 mM NaCl, 2 mM magnesium acetate and 1% Triton X-100, supplemented immediately before use with EDTA-free protease inhibitor (Pierce mini tablet), at 200 µl per 10^6^ cells. For experiments measuring cadherin levels, cells were not dissociated. Instead, monolayers were washed in situ with 1× PBS and lysed directly in the well to preserve the integrity of cadherin surface proteins. Lysates were rotated end over end for 10–15 min at 4 °C and clarified at 5,000 × g for 5 min at 4 °C. Protein concentration was determined by BCA assay (Pierce) relative to an albumin standard curve. Lysates (3–5 µg per lane) were denatured in 1× Laemmli reducing sample buffer at 95 °C for 5 min, resolved on Bolt 4–12% Bis-Tris Plus gels in 1× MOPS at 155 V, and transferred to nitrocellulose by semi-dry transfer. Even loading and transfer were confirmed by Ponceau S staining. Membranes were blocked in EveryBlot blocking buffer (Bio-Rad) for 30 min at room temperature and incubated with primary antibodies overnight at 4 °C. After washing in 3-5 times 1× TBST, membranes were incubated with HRP-conjugated secondary antibody (1:10,000) for 1 h at room temperature, washed 3-5 times, and developed with enhanced chemiluminescence substrate, visualized by exposure to film then scanning or on a Bio-Rad ChemiDoc imaging system. Primary and secondary antibodies are listed in table S8.

### Immunofluorescence and confocal microscopy

Adherent cells were washed once with 1X PBS and fixed for 10 minutes in 4% paraformaldehyde at room temperature. Cells were then washed three times with 1X PBS and permeabilized and blocked for 1 hour at 4 °C in permeabilizing and blocking (PB) solution. Cells were subsequently incubated at 4 °C with primary antibodies diluted in permeabilizing and blocking (PB) solution, consisting of 0.1% Triton-X + 5% Donkey serum in 1×PBS. After three PBS washes, secondary antibodies were added in permeabilization/blocking solution and incubated for 1 hour at 4 °C. Following two PBS washes, nuclei were counterstained with 0.2 μg/mL DAPI in PBS for 10 minutes at room temperature. Imaging was conducted on an Olympus FV3000 confocal microscope. Primary and secondary antibodies are listed in table S8.

### CUT&RUN

CUT&RUN was performed using CUT&RUN Assay Kit according to the manufacturer’s instructions. A total of 500,000 freshly isolated viable cells were input per sample. Two biological replicates were performed for each condition. Sequencing libraries were generated using NEBNext Multiplex Oligos for Illumina and NEBNext Ultra II DNA Library Prep with Sample Purification Beads. Libraries quality was assessed using Agilent Bioanalyzer. Libraries were sequenced on an Illumina NovaSeq 6000 platform.

### IP-Mass spectrometry

#### GFP pull-down

GFP-tagged SMAD4 and associating proteins were isolated by GFP nanobody capture and proteolytic elution, as previously described(*125*). Briefly, 10^7^ cells per condition were lysed in 50 mM HEPES-KOH pH 7.5, 200 mM NaCl, 2 mM Mg(OAc)_2_, 1% Triton X-100, 1 mM DTT and 1× EDTA-free protease inhibitor cocktail (Roche) for 1 h at 4 °C with rotation. Lysates were then cleared by centrifugation at 20,000 × g for 20 min at 4 °C. Pierce streptavidin magnetic beads (50 µL; Thermo) were loaded with 16.7 µg biotinylated His14-Avi-SUMO^Eu1^-anti-GFP nanobody for 20 min on ice, then blocked with 100 µM biotin for 5 min, and washed into wash buffer (lysis buffer with 0.015% Triton X-100). Cleared lysates were incubated with the GFP nanobody beads for 1 h at 4 °C with rotation, washed four times with 1 mL wash buffer, and eluted natively by cleavage with 250 nM SENP^EuB^sup in wash buffer for 30 min at 4 °C.

### Sample preparation

From the IP elutions, a buffer exchange was carried out using a modified SP3 protocol(*126*). Briefly, ∼250 µg of Cytiva SpeedBead Magnetic Carboxylate Modified Particles (65152105050250 and 4515210505250), mixed at a 1:1 ratio, were added to each sample. 100% ethanol was added to each sample to achieve a final ethanol concentration of at least 50%. Samples were incubated with gentle shaking for 15 minutes. Samples were washed three times with 80% ethanol. Protein was eluted from SP3 beads using 200 mM EPPS pH 8.5 containing trypsin. Samples were digested overnight at 37° C. Acetonitrile was added to each sample to achieve a final concentration of ∼33%. Each sample was labelled, in the presence of SP3 beads, with ∼62.5 µg of TMTpro reagents (ThermoFisher Scientific). Following confirmation of satisfactory labelling (>97%), excess TMT was quenched by addition of hydroxylamine to a final concentration of 0.3%. The full volume from each sample was pooled and acetonitrile was removed by vacuum centrifugation. The samples were acidified with formic acid and desalted by StageTip eluted into autosampler inserts (Thermo Scientific), dried in a speedvac and reconstituted with 5% Acetonitrile, 5% formic acid for LC-MS/MS analysis.

### Liquid chromatography and tandem mass spectrometry

Mass spectrometric data were collected on an Orbitrap Eclipse mass spectrometer coupled to a Proxeon NanoLC-1200 UHPLC (Thermo Fisher Scientific). The 100 µm capillary column was packed in-house with 35 cm of Accucore 150 resin (2.6 μm, 150Å; ThermoFisher Scientific). Data were acquired for 180 min per run. A FAIMS device was enabled during data collection and compensation voltages were set at -40V, -60V, and -80V(*127*). MS1 scans were collected in the Orbitrap (resolution – 60,000; scan range – 400-1600 Th; automatic gain control (AGC) – standard; maximum ion injection time – automatic). MS2 scans were collected in the Orbitrap following higher-energy collision dissociation (HCD; resolution – 50,000; AGC – 250%; normalized collision energy – 36; isolation window – 0.5 Th; maximum ion injection time – 100 ms.

### Stimulation with NGS-Wnt / RSPO2 or CHIR99021

UBE2Z⁺^/^⁺ and UBE2Z⁻^/^⁻ H1 hPSCs were seeded onto Geltrex-coated plates as described above. After overnight culture, cells were washed with DMEM/F12 and medium was replaced with CDM2 supplemented with NGS-WNT-FC (0.3-3 nM) and/or RSPO2 (25 nM), or CHIR99021 (0.25–6 µM). Cells cultured in CDM2 alone served as unstimulated controls. After 24 h of treatment, cells were collected for RNA extraction, and expression of WNT target genes (*AXIN2*, *SP5*, and *DKK1*) was measured by qPCR as described above.

### C2BBe1 arrayed growth screen

CRISPRi C2BBe1 cells were grown until ∼40% confluent, then transduced with lentivirus carrying GFP-expressing sgRNA vectors targeting UBE2Z, UBA6, CTNNB1 or control sgRNAs, at an MOI of 0.3 to 0.5. Transduction occurred by adding lentivirus to the medium of cells in culture (no dissociation). After ∼2 days, cells were dissociated with pre-warmed Trypsin-EDTA (0.25%), and %GFP+ cells were measured by flow cytometry. Dissociated cells were then replated for culture and subsequently sampled again by flow cytometry each time cells were passaged over the course of 2-3 weeks of growth; cells were passaged before reaching confluence throughout, to avoid contact-induced differentiation. Growth phenotypes at each sample point on day n were represented as Log_2_(Day n GFP+ / Day 2 GFP+) normalized to that of non-targeting control sgRNAs. n = 2 biological replicates per sgRNA and 2 sgRNAs per target.

### UBE2Z^−/−^ suppressor screen

To identify perturbations that rescue the UBE2Z-deficiency phenotype during primitive streak differentiation, we performed a FACS-based CRISPRi suppressor screen in UBE2Z^−/−^ CRISPRi H1 hPSCs, with barcoded control UBE2Z^+/+^ CRISPRi H1 hPSCs spiked into the culture to benchmark the rescue. UBE2Z^−/−^ CRISPRi H1 hPSCs were transduced as described for the genome-wide screen with the top-5 hCRISPRi-v2 library, targeting an infection rate of 35% and maintaining ≥1,000× representation per element. In parallel, UBE2Z^+/+^ CRISPRi H1 hPSCs were transduced at the same target infection rate with a control sublibrary of 44 non-targeting, uniquely barcoded sgRNAs absent from the top-5 sublibrary, allowing wild-type control cells to be identified by sequencing. After transduction, the two populations were puromycin selected separately, which was performed as described for the initial genome-wide screen, and were expanded independently to >95% BFP+. Upon plating for differentiation, barcoded UBE2Z^+/+^ control cells were spiked into the UBE2Z^−/−^ screen population at ∼4% of the total (37.1 × 10^6^ control cells into 928 × 10^6^ screen cells), such that both genotypes experienced identical media, handling, and differentiation kinetics within the same dish. The mixed population was dissociated to single cells with Accutase, and seeded onto Geltrex-coated 15 cm plates at ∼40,000 cells/cm^2^ in mTeSR Plus supplemented with Y-27632 (10 μM). Twenty-four hours after seeding, cells were differentiated to primitive streak as described above. After 24 h of differentiation, cells were collected, processed, and sorted for the top and bottom 15% of BRACHYURY expression as described for the genome-wide screen. Collected sorted cells were processed identically to the genome-wide screening workflow. Gene-level phenotypes from the suppressor screen are provided in table S3.

### Total proteome mass spectrometry

#### Sample preparation

Cells were lysed in UREA denaturing buffer (8M Urea, 150mM NaCl, 50mM EPPS pH8.0, containing mammalian HALT protease inhibitor cocktail (Sigma), and Phos-STOP) Cell lysates were sonicated on ice for 10 seconds at level 5, and resultant extracts were clarified by centrifugation for 10 minutes at 15,000xg at 4°C. Lysates were quantified by BCA and ∼50 μg of protein was reduced with TCEP (10mM final concentration for 30 min) and alkylated with Chloroacetamide (20mM final concentration) for 30 minutes. Proteins were chloroform-methanol precipitated using the TMT protocol(*128*), reconstituted in 200 mM EPPS (pH 8.5), digested by Lys-C for 2h at 37 degrees (1:200 w:w LysC:protein) and then by trypsin overnight at 37°C (1:100 w:w trypsin:protein). ∼25 μg of protein was labeled with 62.5 µg of TMTpro for 120 min at room temperature. After labeling efficiency check, samples were quenched with a hydroxylamine solution to a final concentration of ∼0.3% (w. in water), pooled into a single multiplexed sample, and desalted C18 solid-phase extraction (SPE) (SepPak, Waters). Pooled samples were offline fractionated with basic reverse phase liquid chromatography (bRP-LC) into a 96-well plate and combined for a total of 24 fractions(*129*) before desalting using a C18 StageTip (packed with Empore C18; 3M Corporation), and subsequent LC–MS/MS analysis.

### Liquid chromatography and mass spectrometry

Mass spectrometry data were collected using a Orbitrap Ascend mass spectrometer (Thermo Fisher Scientific, San Jose, CA) coupled with Neo Vanquish liquid chromatograph. Peptides were separated on a 100 μm inner diameter microcapillary column packed with ∼35cm of Accucore C18 resin (2.6 μm, 150 Å, Thermo Fisher Scientific). For each analysis, we loaded ∼2 μg onto the column. Peptides were separated using a 90 min gradient of 5 to 29% acetonitrile in 0.125% formic acid with a flow rate of 300 μL/min. The scan sequence began with an Orbitrap MS spectrum with the following parameters: resolution 60K, scan range 350-1350, automatic gain control (AGC) target 100%, maximum injection time “auto,” and centroid spectrum data type. We use a cycle time of 1s for MS^2^ analysis which consisted of HCD high-energy collision dissociation with the following parameters: resolution 50K, AGC 200%, maximum injection time 150ms, isolation window 0.6 Th, normalized collision energy (NCE) 36%, and centroid spectrum data type. Dynamic exclusion was set to automatic. The FAIMS compensation voltages (CV) were -30, -50, and -70V.

### Screen phenotype scoring

#### Phenotype scoring

Reads from the genome-wide screens, suppressor screen, and sublibrary validation screens were counted against the hCRISPRi-v2 library(*44*), with a pseudocount of 1 added to each sgRNA per sample. Within the genome-wide differentiation screens, sgRNAs with less than 250 total counts summed across all samples were excluded from analysis. This resulted in the analysis of 103,241 sgRNAs, including 1,894 non-targeting controls.

For each screen, a guide-level phenotype was calculated as the log2 ratio of sgRNA counts between the two FAC sorted bins. Phenotype score ratios for each category of screen sample type are described here:

• *hPSCs*: log2(NANOG low / high).

- Positive values indicate knockdown leads to loss of pluripotency.

• *Ectoderm differentiation*: log2(NANOG high / low).

- Positive values indicate knockdown leads to failure to silence NANOG.

• *Primitive streak differentiation*: log2(BRACHYURY low / high).

- Positive values indicate knockdown leads to failure to induce BRACHYURY.

• *Primitive streak suppressor screen*: log2(BRACHYURY high / low).

- Positive values indicate knockdown rescues BRACHYURY expression relative to UBE2Z^-/-^ control cells.

### Normalization and Mann-Whitney U test

Within each screen, phenotypes scores were normalized to the median score of non-targeting control sgRNAs. Phenotype scores were generated for each perturbed gene by calculating the mean of the three sgRNAs with the largest absolute phenotypes, with sgRNAs pooled across all of the gene’s transcription start sites. Genes were scored if they had at least three sgRNAs passing filtering were scored (18,642 genes). Significance was assessed by two-sided Mann-Whitney U test for each gene, comparing the three sgRNAs with the largest absolute phenotype score with all non-targeting sgRNAs in the same comparison.

### Hit calling and control pseudo-genes

For each screen, hits were called by taking into account the perturbation effect size on marker gene expression (log2 fold change) and the Mann-Whitney significance score. This score was defined |gene-level phenotype| × −log10(Mann-Whitney P), k set based on an empirical false discovery rate (FDR) estimated from non-targeting controls. To generate non-targeting “pseudo-genes”, 5 sgRNAs were randomly drawn, and the three with the largest absolute phenotypes were used for effect-size and P value scoring as in the targeting sgRNA gene-level scoring. A total of 5,000 pseudo-genes were generated. The FDR at a given cutoff was estimated by dividing the number of genes expected to pass by chance (based on non-targeting pseudo-genes) by the number of genes that actually passed. The cutoff was set at the most lenient level that kept this FDR at or below 10%, and genes passing the threshold were called positive or negative hits based on the direction of the effect.

### Bulk RNA-seq analysis

For each sgRNA, n = 3 replicate wells, treated as independent biological replicates. Gene-level differential expression between knockdown and non-targeting control samples was computed in the Plasmidsaurus analysis pipeline using edgeR, with a negative binomial generalized linear model and quasi-likelihood F-test. P values were adjusted across all tested genes by the Benjamini–Hochberg method. For volcano plots, genes with FDR < 0.05 and |log2 fold change| > 0.25 were considered significantly changed. Preranked gene set enrichment analysis was performed with GSEApy against the MSigDB Hallmark gene sets (fig. S7I). Knockdown efficiency was assessed by comparing counts per million (CPM) of each target gene between knockdown and control sgRNAs. Concordance between knockdowns was assessed by Pearson correlation of gene-level log2 fold changes, using genes detected in both comparisons. For gene-set heatmaps, genes were filtered to those with CPM > 1 in at least three samples, and values were log2(CPM + 1)-transformed. Each sample was expressed as log2 fold change relative to the mean of the non-targeting control samples, and values were averaged across replicates within each sgRNA. The color scale is capped at ±1. Control sgRNAs are shown first, followed by the remaining sgRNAs ordered by hierarchical clustering (average linkage on 1 − Pearson correlation of their log₂ fold-change profiles).

### Perturb-seq processing and analysis

#### Read alignment and preprocessing

Sequencing reads were processed with Cell Ranger Count v7.1.0 (10x Genomics) against the human reference transcriptome GRCh38-2020-A, with intronic reads included. Across 15 lanes, 379,078 cell-associated barcodes were called. Filtered feature-barcode matrices generated by Cell Ranger were used as the starting point for all downstream analyses, which were performed in Python v3.8.10 using Scanpy v1.9.8, pandas v1.5.3, NumPy v1.24.4 and SciPy v1.10.1.

### sgRNA assignment

sgRNA assignment was performed separately for each lane, considering only the sgRNAs of the sublibrary loaded in that lane. For each, we fit a Gaussian kernel density estimate (scipy.stats.gaussian_kde, bandwidth factor 0.3) to the per-cell UMI counts. Because sgRNA UMI counts were bimodal, with a low background mode and a high expression mode, we set each sgRNA’s threshold at the first local minimum of the density (estimated over 100 log-spaced points). A cell was given an assignment for every sgRNA whose UMI count exceeded that sgRNA’s threshold. Cells assigned one sgRNA were retained for downstream analysis. Among cells with at least one sgRNA, 84–92% carried a single sgRNA (fig. S3B). This yielded 167,768 single-sgRNA cells.

### Cell normalization

Cells were defined by Cell Ranger cell calling and the single-sgRNA filter described above. Counts were normalized to 10,000 per cell and log-transformed.

### Knockdown efficiency

Knockdown was quantified for each sgRNA as the fraction of target mRNA remaining relative to non-targeting control cells. For each cell, we divided target-gene counts by total counts. We then took the mean of this ratio across cells carrying the sgRNA and divided it by the same mean across all non-targeting control cells of the same sample (same condition and sublibrary).

### Per-perturbation expression profiles

Transcriptional effects of each knockdown were summarized at the target-gene level in two ways. First, CP10k log-normalized expression was z-scored gene-by-gene against the non-targeting control cells of the same condition ((x − μ_NT)/σ_NT, with σ_NT floored at 0.1 to avoid inflating lowly expressed genes), averaged across cells carrying each sgRNA, then across sgRNAs targeting the same gene. These mean z-score profiles were used for perturbation similarity, MDE and the WNT score. Second, log2 fold changes from differential expression (below) were used for the marker heatmaps in Fig. 2E, which show target genes with a significant energy distance in that condition. Aberrantly upregulated genes were defined as genes lowly expressed in control cells (mean <2 UMIs) that were induced with log2 fold change >1 at adjusted p <0.05 in ≥2 perturbations, or a maximum log2 fold change ≥3.

### Differential gene expression

Within each condition, cells carrying any sgRNA against the same target gene were pooled and compared with all non-targeting control cells of that condition using a two-sided Wilcoxon rank-sum test on CP10k log-normalized expression with Benjamini–Hochberg adjustment. Genes were called differentially expressed at adjusted p <0.05, |log₂FC| >0.3, and detection in ≥10% of cells of the perturbation group. To estimate the background rate of differential expression (fig. S3F), each non-targeting sgRNA with ≥10 cells was compared in the same way with the remaining non-targeting cells of that condition, applying the same thresholds.

### Energy distance test

Perturbations with a significant transcriptional effect were identified using the energy-distance (E-distance) test from scPerturb v0.1.0(*130*), applied separately to each of the four samples (each hPSC sample analysed with its own sublibrary). sgRNAs with ≥100 cells were scored by energy distance test, and all sgRNAs were randomly downsampled to 100 cells. The 2,000 most highly variable genes were selected from raw counts (scanpy.pp.highly_variable_genes, flavor = “seurat_v3”) and the normalized data reduced to 50 principal components. For each sgRNA, the E-distance to the pooled non-targeting control cells was computed from squared Euclidean distances in PCA space, and significance was assessed by permutation (scperturb.etest; 1,000 permutations of perturbation and control labels; minimum attainable p = 0.001). P-values were adjusted across all sgRNAs within a sample by Benjamini–Hochberg; a target gene was considered significant if at least one of its sgRNAs reached adjusted p <0.05.

### Leiden clustering and identification of perturbation-specific states

Cells from each condition (hPSC with both sublibraries combined, ectoderm, and primitive streak) were clustered separately. From CP10k log-normalized expression, the 2,000 most highly variable genes were selected, data were reduced to 50 principal components, a 15-nearest-neighbour graph was constructed, and cells were clustered with the Leiden algorithm at resolution 0.75. This gave 14 hPSC, 11 ectoderm and 13 primitive streak clusters. To identify clusters depleted of control cells, the number of non-targeting control cells in each cluster was compared with the control-cell fraction of the whole condition (6.08% hPSC, 9.36% ectoderm, 8.05% primitive streak) by one-sided binomial test (scipy.stats.binomtest, alternative = “less”), with Benjamini–Hochberg adjustment applied within each condition. Clusters with adjusted p <0.05, ≤1% control cells and ≥100 cells were classified as perturbation-specific states (Fig. 2D).

### Perturbation similarity and minimum-distortion embedding

Perturbations with similar transcriptional effects were grouped using primitive streak cells (Fig. 2H). The 2,000 genes with the highest Fano factor (variance/mean of CP10k-normalized expression, before log transformation) were selected, and target-gene z-score profiles were restricted to these genes and to the target genes with a significant energy distance. Pairwise Pearson correlations between expression profiles were computed and clustered hierarchically (complete linkage on 1 – Pearson r). The tree was cut at a correlation of 0.45 (distance 0.55; scipy.cluster.hierarchy.fcluster). Clusters with 3 or more members were annotated. For two-dimensional visualization, profiles were embedded by minimum-distortion embedding (pymde.preserve_neighbors; embedding dimension 2, 10 nearest neighbours, random initialization, random seed 62; PyMDE v0.2.3) (*131*).

### WNT score

WNT pathway transduction per perturbation was quantified in primitive streak cells using the broad WNT target gene list described below (117 genes, of which 110 were detected). For each perturbation, the WNT score was the sum of its mean z-scores (see Per-perturbation expression profiles) across these 110 genes; negative values indicate reduced WNT target expression relative to non-targeting controls. Scores were ranked across primitive streak target genes with a significant energy distance (Fig. 5C).

### Single-cell timecourse of differentiation data processing

Sequencing reads from the multiplexed differentiation timecourse were processed with Cell Ranger Multi v9.0.1 (10x Genomics) against the human reference transcriptome GRCh38-2024-A, using the Next GEM 3′ Gene Expression v3 and CellPlex Multiplexing Capture library types. Cells were assigned to samples by their Cell Multiplexing Oligo.

### DepMap analyses

Cancer cell line dependency and expression data were obtained from the Cancer Dependency Map (DepMap Public 26Q3). Cell line lineage annotations were taken from the OncoTree lineage field of the DepMap sample metadata. Cell lines were classified as *UBE2Z*-dependent if their *UBE2Z* Chronos gene effect score was below −0.75, yielding 80 of 1,361 lines with *UBE2Z* data (Fig. 5G). The relationship between *UBE2Z* and *CTNNB1* dependency was assessed by Pearson correlation across all lines with data for both genes, and separately within colorectal (“Bowel”) and non-colorectal lines (fig. S7A, S7C). Codependencies were extracted from the DepMap-reported codependency analysis for *UBE2Z*; all genes with a positive correlation and a Benjamini–Hochberg-corrected q-value below 0.1 are shown, ranked by Pearson correlation (Fig. 5H). Enrichment of lineages (OncoTree) among *UBE2Z*-dependent lines was tested by two-sided Fisher’s exact test, comparing the proportion of each lineage among *UBE2Z*-dependent versus remaining lines (fig. S7B). Expression of canonical WNT target genes (*AXIN2*, *SP5*, *LGR5*) in *UBE2Z*-dependent versus remaining lines was compared by two-sided Mann–Whitney U test, limited to cell lines with expression data (Fig. 5I, S7D).

### Flow cytometry analysis

Flow cytometry data were analyzed in FlowJo 10.10.0. Cells were gated on FSC-A/SSC-A to exclude debris, then on FSC-A/FSC-H to exclude doublets, and subsequently on viability dye exclusion to select live cells when applicable. Percentages reported on each plot are of the parent gate (fig. S1E). Marker-positive gates were set using undifferentiated hPSCs processed in parallel for each experiment. The percentage of BRACHYURY⁺ cells and of NANOG⁻SOX2⁺ cells were quantified from these gates (Fig.s 1B–1C, 3A, 4D, S4I, S6C). For histogram overlays comparing genotypes, distributions are displayed normalized to mode (Fig.s 5B, S6C). Sort bin definitions for the genome-wide screens are described under Genome-wide CRISPRi screening.

### Gene expression program identification by cNMF

cNMF version 1.7.1 was run on the full Perturb-Seq dataset spanning all differentiation conditions, following the recommended pipeline. To select the number of programs, K, cNMF was run with K ranging from 5-39, with 20 iterations each. K=25 was selected as it was a local optimum of solution stability with lower reconstruction error than the stability optima at lower K values. Ultimately, cNMF was run with K=25 using 200 iterations, to increase the robustness of the final program estimates. Default parameters were used, except the density_threshold parameter was set to 0.1 for filtering outlier spectra prior to clustering. The resulting programs were named based on assessing their top weighted genes in the gene_spectra_score file output by cNMF.

### Projection of gene expression programs onto the differentiation timecourse

Filtered feature-barcode matrices for each multiplexed sample (hPSC, and ectoderm or primitive streak at 6, 12, 18 and 24 h; two lanes each) were combined in Scanpy, giving 8,119 cells. Cells with fewer than 8,000 UMIs were removed (464 cells), and counts were normalized to 10,000 per cell and log-transformed. Cells in the lowest 1% of GAPDH expression were then removed, leaving 7,578 cells for analysis. Usage of the 25 GEPs identified by cNMF in the Perturb-seq data was estimated for each timecourse cell with starCAT (starcatpy(*132*)). The reference was the cNMF gene spectra (table S2) for all 22,171 genes, with negative values set to zero; 21,576 of these genes were detected in the timecourse data. starCAT was run on the full-transcriptome normalized expression matrix (linear scale) to estimate each cell’s usage of every program, normalizing usages to sum to 1 per cell.

### Definition of context-specific WNT target gene sets

Because the WNT/β-catenin transcriptional program is cell-type dependent, WNT target gene sets were defined separately for primitive streak and for C2BBe1 colorectal carcinoma cells. A starting, broad set of candidate WNT target genes was first curated from the Wnt Homepage target gene list (R. Nusse, Stanford University; https://wnt.stanford.edu/target_genes), a manually curated compilation of literature-reported WNT/β-catenin targets, yielding 117 unique gene symbols. Within each context of interest (primitive streak and C2bbe1 cells) *CTNNB1* was knocked down by CRISPRi, and the WNT target genes were defined as genes that were downregulated as a result. For primitive streak, gene-level differential expression was computed for *CTNNB1*-knockdown cells relative to non-targeting control cells at 24 h of primitive streak differentiation in the Perturb-seq screen; candidates detected in ≥10% of CTNNB1-knockdown cells and significantly downregulated (Benjamini–Hochberg adjusted p < 0.05, |log₂ fold change| > 0.3 and log_2_ fold change < −0.5) were retained, defining the 26-gene primitive streak WNT target gene set. For C2BBe1 cells, differential expression was computed from bulk RNA-seq after CTNNB1 knockdown relative to control sgRNAs; candidates significantly downregulated (Benjamini–Hochberg FDR < 0.05) were retained, defining the 41-gene C2BBe1 WNT target gene set. Eighteen genes are shared between the two sets. Full membership of both sets, with the underlying fold changes and p values from both datasets is provided in table S4.

### Western blot quantification

Western blot band intensities were quantified in Fiji (ImageJ2 v2.14.0). Bands were quantified by measuring integrated density within a defined rectangular region of interest (ROI) that enclosed the band. Background signal from the same lane was measured within an identically sized ROI placed immediately above the band in a region free of obvious signal. The integrated density of the background ROI was then subtracted from that of the band ROI yield a background-corrected band intensity used for analysis. Within each lane, intensity was normalized to a loading control band (GAPDH or VINCULIN), quantified by the same workflow, and described relative to the biological control indicated for the experiment.

### CUT&RUN data analysis

Paired-end CUT&RUN sequencing reads were processed using a standardized computational pipeline. Adapter sequences and low-quality read ends were removed with Trimmomatic (v0.39) (*133*) with paired-end mode. The resulting filtered paired reads were retained for downstream analysis. Trimmed reads were aligned to the human reference genome (NCBI36/hg18) using Bowtie2 (*134*) to match the SMAD2/3 ChIP data. Alignments were converted to BAM format using SAMtools (v1.9), coordinate-sorted with Picard SortSam (v2.27.1), and indexed (*135*). PCR duplicates were identified using Picard MarkDuplicates. Using SAMtools, we filtered out duplicate-marked alignments, reads that were not properly paired, and reads with a mapping quality score below 1. BAM files were used for signal quantification. Paired-end fragments were reconstructed from the filtered BAM files for promotor-level quantification. BAM files were sorted by query name, and paired alignments were converted to BEDPE format using BEDTools (*136*). Reads were retained if they mapped to the same chromosome and contained valid genomic coordinates. Each pair was collapsed into a single fragment that spanned the minimum alignment start to the maximum alignment end coordinate. Fragments were sorted by chromosome and genomic position. Genome-wide treatment-pileup tracks were normalized to counts per million (CPM) using a scaling factor of (10^6^/N), where (N) is the number of retained, properly paired aligned fragments per sample. MACS2 (*137*) treatment-pileup and local-lambda tracks were multiplied by this scaling factor, restricted to standard chromosomes, clipped to hg18 chromosome boundaries, sorted, and converted to bigWig format. The resulting tracks were visualized using Integrative Genomics Viewer (*138*) without smoothing. SMAD2/3 ChIP-seq data shown in Fig. 4H were obtained from Brown et al. and were generated in human pluripotent stem cell H9 (*84*).

### IP-Mass spectrometry data analysis

Database searching included all entries from the human UniProt Database (downloaded in May 2021). The database was concatenated with one composed of all protein sequences for that database in the reversed order (*139*). Raw files were converted to mzXML, and monoisotopic peaks were re-assigned using Monocle (*140*). Searches were performed with Comet (*141*) using a 50-ppm precursor ion tolerance and fragment bin tolerance of 0.02. TMTpro labels on lysine residues and peptide N-termini (+304.207 Da), as well as carbamidomethylation of cysteine residues (+57.021 Da) were set as static modifications, while oxidation of methionine residues (+15.995 Da) was set as a variable modification. Peptide-spectrum matches (PSMs) were adjusted to a 1% false discovery rate (FDR) using a linear discriminant after which proteins were assembled further to a final protein-level FDR of 1% analysis (*142*). TMT reporter ion intensities were measured using a 0.003 Da window around the theoretical m/z for each reporter ion. Proteins were quantified by summing reporter ion counts across all matching PSMs. More specifically, reporter ion intensities were adjusted to correct for the isotopic impurities of the different TMTpro reagents according to manufacturer specifications. Peptides were filtered to exclude those with a summed signal-to-noise (SN) < 120 across all TMT channels and < 0.5 precursor isolation specificity. The signal-to-noise (S/N) measurements of peptides assigned to each protein were summed (for a given protein).

### Total proteome mass spectrometry data analysis

Mass spectra were converted to mzXML and monoisotopic peaks were reassigned with Monocole and then database searched using a Comet-based HT using Proteome Discoverer (v2.3.0.420 – Thermo Fisher Scientific) (*140, 142, 143*). Database searching included all canonical entries from the Human reference proteome database (UniProt Swiss-Prot, release 2019_01) and sequences of common contaminant proteins. Searches were performed using a 20 ppm precursor ion tolerance, and a 0.02 Da product ion tolerance for ion trap MS/MS were used. TMT tags on lysine residues and peptide N termini (304.207 Da for TMTpro) and carbamidomethylation of cysteine residues (+57.021 Da) were set as static modifications, while oxidation of methionine residues (+15.995 Da) was set as a variable modification. PSMs were filtered to a 1% false discovery rate (FDR) using linear discriminant analysis using the Picked FDR method, proteins were filtered to the target 1% FDR level (*142*). For reporter ion quantification, a 0.003 Da window around the theoretical m/z of each reporter ion was scanned, and the most intense m/z was used. Peptides were filtered to include only those peptides with >200 summed signal-to-noise ratio across all TMT channels. An isolation purity of at least 0.5 (50%) in the MS1 isolation window was used for samples analyzed without online real-time searching. For each protein, the filtered peptide-spectral match TMTpro raw intensities were summed and log2 normalized to create protein quantification values (weighted average). Using protein TMT quantifications, TMT channels were normalized to the summed TMT intensities for each TMT channel. Normalized log2 protein reporter ion intensities were compared using a Student’s t-test and resultant p-values were corrected using the Benjamini-Hochberg adjustment.

---

**Fig. S1.**
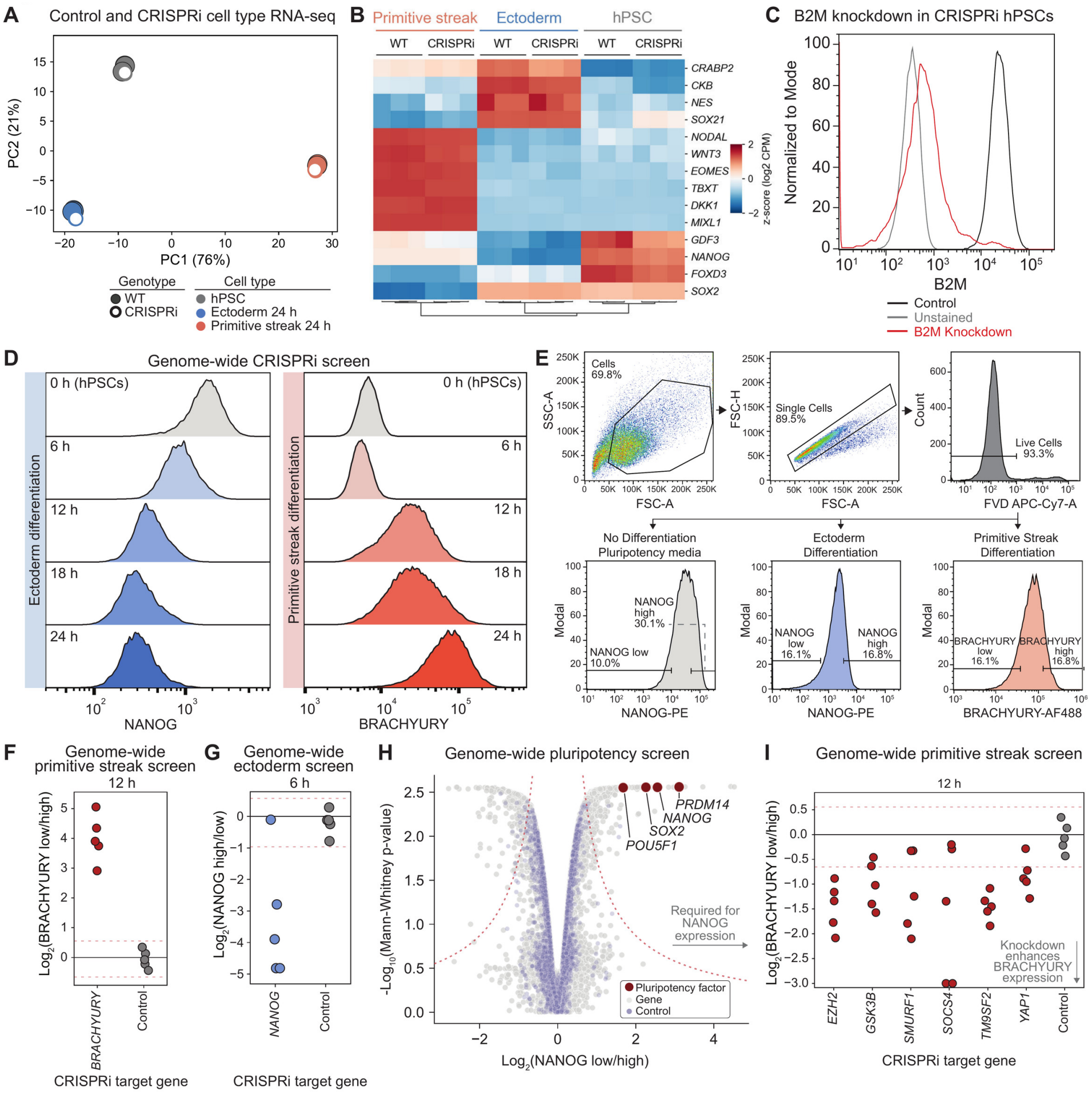
Characterization of CRISPRi hPSCs and setup of genome-wide screens. **(A)** Principal-component analysis of bulk RNA-seq from wild-type (filled circles) and CRISPRi (open circles) H1 hPSCs, and after 24 h of ectoderm (blue) or primitive streak (orange) differentiation. n = 3 independent differentiations per genotype and cell type. **(B)** Lineage marker expression in samples from (A), shown as row z-scores of log₂ CPM. Rows are grouped as ectoderm (*CRABP2*, *CKB*, *NES*, *SOX21*), primitive streak (*NODAL*, *WNT3*, *EOMES*, *BRACHYURY*, *DKK1*, *MIXL1*), and pluripotency (*GDF3*, *NANOG*, *FOXD3*, *SOX2*) markers. Columns are individual replicates, ordered by the hierarchical clustering shown below. **(C)** CRISPRi activity in the H1 CRISPRi line. Flow cytometry of surface B2M in hPSCs transduced with a B2M-targeting sgRNA (red) or a non-targeting control sgRNA (black); unstained cells (grey) shown for reference. **(D)** Marker gene expression dynamics in the library-transduced population during the genome-wide screen. Flow cytometry of NANOG during ectoderm differentiation (blues) and BRACHYURY during primitive streak differentiation (reds) at 6, 12, 18 and 24 h, with a 0 h hPSC timepoint (grey). **(E)** Representative gating strategy for screen sorting. Cells were gated sequentially on FSC-A/SSC-A, FSC-A/FSC-H singlets, and viability dye exclusion; percentages are of the parent gate. Bottom, marker-low and marker-high sort bins for the hPSC screen in pluripotency media (NANOG-PE), ectoderm differentiation (NANOG-PE), and primitive streak differentiation (BRACHYURY-AF488). Differentiation screens used symmetric bins (∼16% per bin); the hPSC screen used a 10% low bin and a 30% high reference bin. **(F)** Internal positive control for the primitive streak screen. Enrichment scores at 12 h for individual sgRNAs targeting BRACHYURY (dark red) and non-targeting control sgRNAs (grey); each point is one sgRNA. Dotted lines, ±2 SD of the non-targeting control distribution. **(G)** Internal positive control for the ectoderm screen. As in (F), at 6 h, for sgRNAs targeting NANOG (blue). **(H)** Internal positive control for the hPSC screen. Volcano plot of gene-level phenotypes in cells maintained in pluripotency media. Dark red, canonical pluripotency transcription factors (*POU5F1*, *NANOG*, *SOX2*, *PRDM14*); grey, all other genes; light purple, non-targeting controls. Curved pink dotted lines, 10% FDR. **(I)** Enrichment scores at 12 h of primitive streak differentiation for individual sgRNAs targeting *EZH2*, *GSK3B*, *SMURF1*, *SOCS4*, *TM9SF2* and *YAP1*, and non-targeting control sgRNAs, plotted as in (F). Two *SOCS4* sgRNAs with enrichment scores below the axis limit (−5.16 and −5.70) are plotted at −3.

**Fig. S2.**
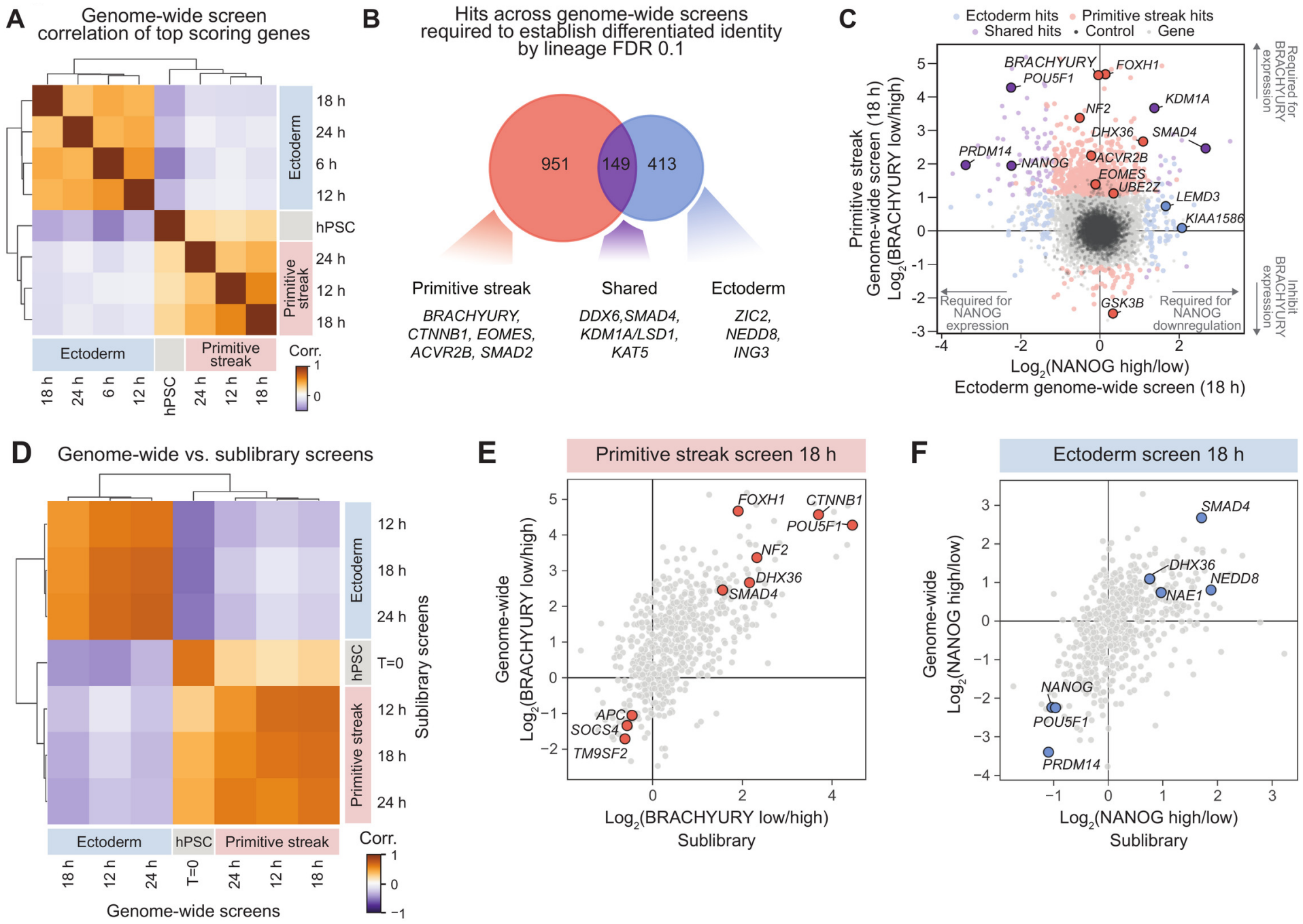
Reproducibility and cross-validation of genome-wide CRISPRi screening. **(A)** Pairwise Pearson correlation of gene-level log_2_ fold changes across genome-wide CRISPRi screens, hierarchically clustered. Correlations were computed on the union of the 200 most positively and 200 most negatively scoring genes from each screen. **(B)** Venn diagram of genes whose knockdown impaired primitive streak or ectoderm differentiation. A gene counts as a hit in a lineage if it passes a 10% FDR threshold at any timepoint. Representative genes with previously described roles in the relevant lineage are listed below the diagram. **(C)** Comparison of gene-level phenotypes from the genome-wide primitive streak and ectoderm screens at 18 h. Each point is one perturbed gene, colored by whether it scored as a hit in the primitive streak screen (pink), the ectoderm screen (blue), or both (purple); light grey, genes that did not score; dark grey, non-targeting controls. Selected genes are labeled. **(D)** Pairwise Pearson correlation of gene-level phenotypes between genome-wide and sublibrary screens, for genes included in the sublibrary. Columns, genome-wide screens; rows, sublibrary screens, hierarchically clustered. **(E)** Comparison of gene-level phenotypes between the genome-wide and sublibrary primitive streak screens at 18 h. Each point is one gene in the sublibrary. Known regulators and hits followed up in this study are highlighted in red. **(F)** As in (E), for the genome-wide and sublibrary ectoderm screens at 18 h, with highlighted genes in blue.

**Fig. S3.**
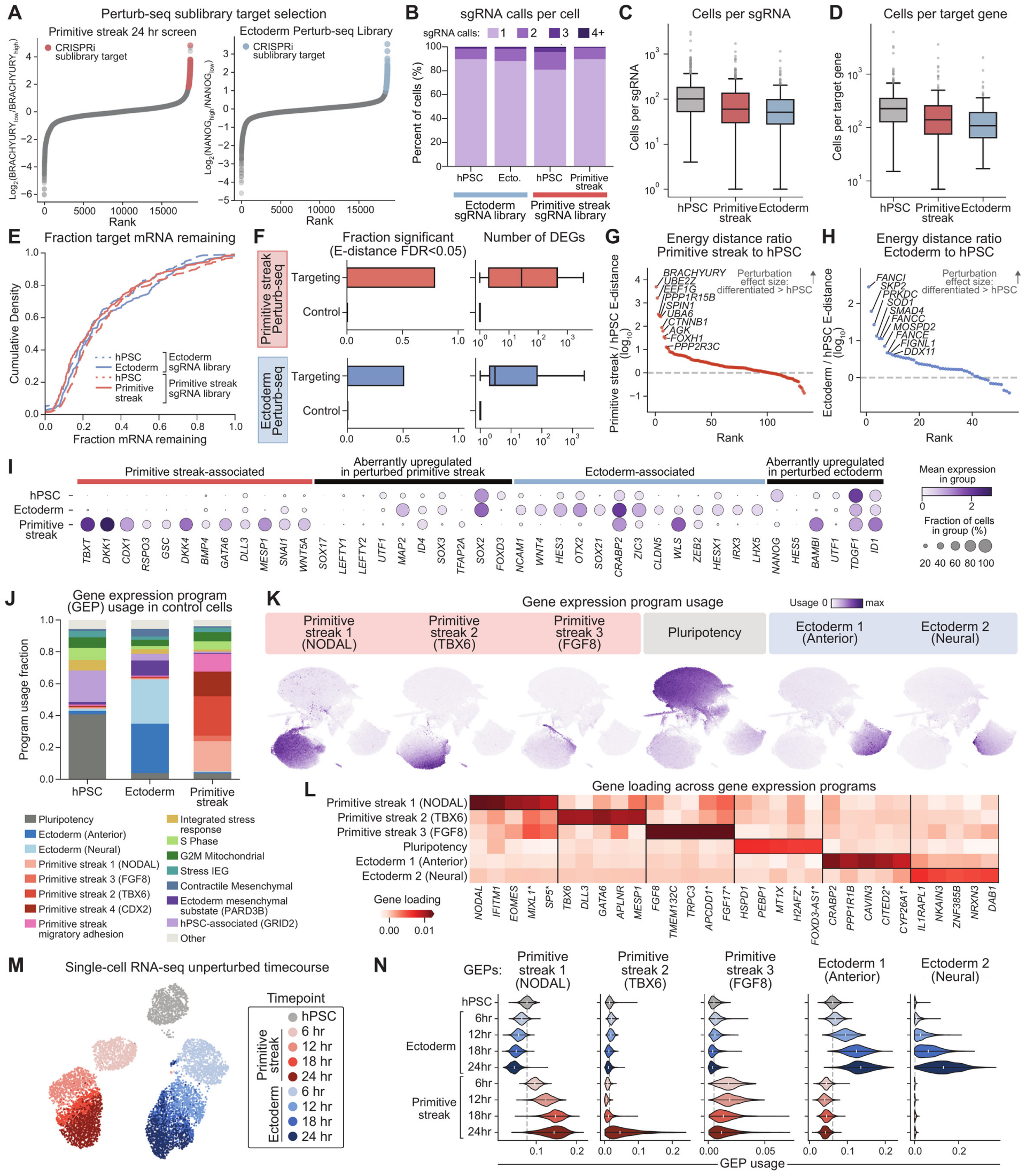
Quality control and gene expression program decomposition of Perturb-seq screens. **(A)** Selection of Perturb-seq sublibrary targets. Genes ranked by phenotype in the genome-wide CRISPRi screens at 24 h. Red, genes included in the primitive streak Perturb-seq sublibrary; blue, genes included in the ectoderm sublibrary. **(B)** sgRNA calls per cell, shown as the percentage of cells assigned one, two, three, or four or more sgRNAs, for each condition within each sublibrary. Only cells with a single sgRNA call were retained for downstream analysis. **(C)** Cells recovered per sgRNA in each condition. Boxes, interquartile range; centre line, median; whiskers, 1.5 × IQR; points, outliers. **(D)** Cells recovered per target gene, plotted as in (C). Two sgRNAs per target gene. **(E)** On-target knockdown efficiency. Cumulative distribution of residual target mRNA in cells carrying a targeting sgRNA, expressed as a fraction of the mean expression in non-targeting control cells of the same condition (sgRNAs with ≥40 cells shown). **(F)** Fraction of perturbations with a significant transcriptional phenotype (left; energy distance test, FDR < 0.05) and number of differentially expressed genes per perturbation (right; Wilcoxon rank-sum test, Benjamini–Hochberg FDR < 0.05, |log₂ fold change| > 0.3, detected in ≥10% of perturbed cells), for targeting and non-targeting control sgRNAs in each Perturb-seq experiment. Box plots as in (C). **(G)** Perturbation effect size in primitive streak cells relative to hPSCs. Perturbations ranked by the log_10_ ratio of their energy distance in the differentiated condition to that in hPSCs; values above zero indicate a larger transcriptional effect during differentiation than in pluripotency. Selected genes labelled. Only perturbations with a significant energy distance in at least one condition are shown. **(H)** Perturbation effect size in definitive ectoderm cells relative to hPSCs, plotted as in (G). **(I)** Marker gene expression in non-targeting control cells across the three conditions. Dot size, fraction of cells in which the gene is detected; color, mean expression among expressing cells. Genes are grouped as primitive streak-associated, aberrantly upregulated in perturbed primitive streak, ectoderm-associated, and aberrantly upregulated in perturbed ectoderm. **(J)** Mean gene expression program (GEP) activity in non-targeting control cells for each condition. GEPs (k = 25) were derived by consensus non-negative matrix factorization (cNMF) and are named for their top-loading gene. Programs contributing <3% in any condition are grouped as “Other.” **(K)** Per-cell activity of the six lineage- and pluripotency-associated GEPs, projected onto the UMAP embedding from Fig. 2B. Color, program activity scaled independently per program. **(L)** Gene loadings for the six programs in (K), showing five representative genes per program. Genes were ranked by specificity margin, with selection criteria given in Materials and Methods; asterisk, gene selected for biological relevance rather than raw rank. The full ranked list is given in table S2. **(M)** UMAP embedding of single-cell RNA-seq from an unperturbed differentiation time course, colored by timepoint. Cells were collected from hPSCs and at 6, 12, 18 and 24 h of primitive streak or ectoderm differentiation. **(N)** GEP activity across the unperturbed time course in (M), shown for the five lineage programs. Violins, distribution of per-cell program activity; white point, median; dashed line, hPSC median activity.

**Fig. S4.**
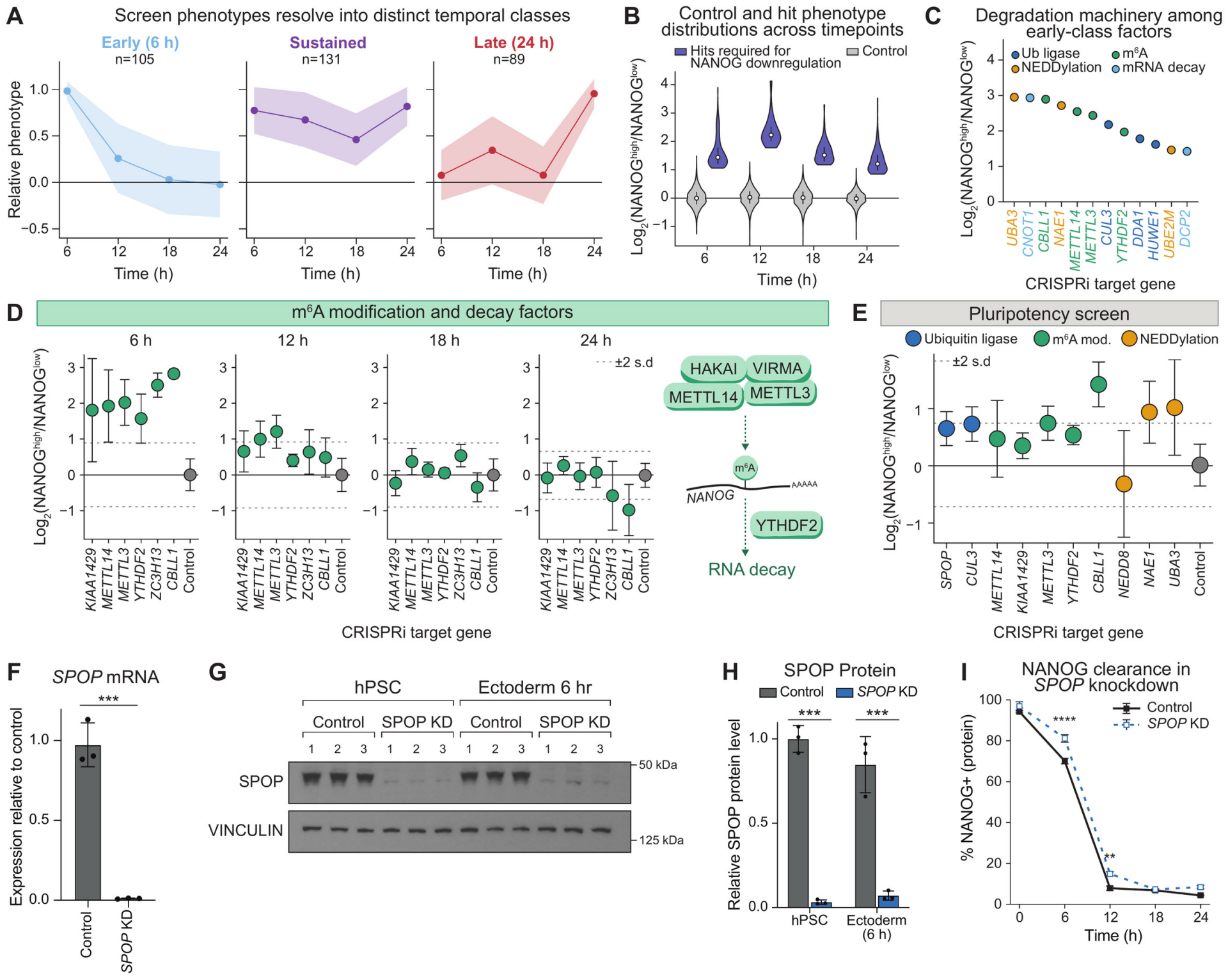
Ectoderm screen temporal phenotypes and validation of SPOP-dependent NANOG degradation. **(A)** Temporal classes of screen phenotypes. Genes with a significant phenotype at any ectoderm timepoint (curved empirical FDR 5%; n = 759 with data at all four timepoints) were Z-scored against non-targeting sgRNAs at each timepoint, normalized to their peak phenotype, and clustered by k-means (k = 4, selected by silhouette score and bootstrap stability). Shown are the three classes of genes with positive phenotypes (required for NANOG downregulation) — early, sustained and late — as mean normalized trajectory per class ±1 SD. A fourth cluster peaking only at 18 h (n = 99), composed largely of single-timepoint hits, is not shown. **(B)** Distributions of gene-level phenotypes at each ectoderm screen timepoint for genes required for NANOG downregulation (positive hits, curved empirical FDR 5%, defined as in Fig. 3B; purple) and for non-targeting control pseudo-genes (grey; 5,000 per timepoint, each the mean of the three largest-|L2FC| of five randomly drawn non-targeting sgRNAs, as used for hit calling). White points, median; bars, interquartile range. Control sgRNA variance did not differ between 6, 12 and 18 h (Brown–Forsythe test, p = 0.52) and was lower at 24 h (SD 0.33 vs. 0.45–0.46; p = 1×10^-28^ across all four timepoints), indicating that the 24 h screen was not less sensitive and that differences in phenotype magnitude across the timecourse do not reflect increased noise. **(C)** Genes annotated with function in RNA or protein turnover machinery by GSEA within the early temporal class, ranked by 6 h phenotype and colored by pathway. **(D)** As in Fig. 3D, for m^6^A modification and decay factors at each ectoderm screen timepoint. Right, schematic of m^6^A dependent *NANOG* mRNA modification and decay. **(E)** As in Fig. 3D, for the indicated genes in the genome-wide CRISPRi screen performed in pluripotency media. **(F)** *SPOP* mRNA in non-targeting control and SPOP-knockdown hPSCs, measured by qPCR and plotted relative to control. Mean ± SD, n = 3 independent biological replicates. Two-tailed unpaired t-test on log₂-transformed values; ***p < 0.001. **(G)** SPOP protein in non-targeting control and SPOP-knockdown cells, in hPSCs and at 6 h of ectoderm differentiation, measured by western blot. VINCULIN, loading control. n = 3 biological replicates. **(H)** Quantification of (G). SPOP signal normalized to VINCULIN and plotted relative to control hPSCs. Mean ± SD, n = 3 independent differentiations performed in parallel. Two-way ANOVA on log_2_-transformed values with sgRNA and differentiation state as factors, followed by Šídák’s multiple comparisons test; ***p < 0.001. **(I)** Percentage of NANOG-positive cells during ectoderm differentiation in control and *SPOP*-knockdown cells, measured by intracellular antibody staining and flow cytometry, gated on sgRNA-expressing (GFP⁺) cells. Mean ± SEM; control, n = 6 (two non-targeting sgRNAs, 3 independent differentiations each), the same control data shown in Fig. 3A; *SPOP* KD, n = 2 independent differentiations, performed in parallel. Two-way ANOVA (time × condition) with Bonferroni-corrected comparisons at each timepoint; ****p < 0.0001.

**Fig. S5.**
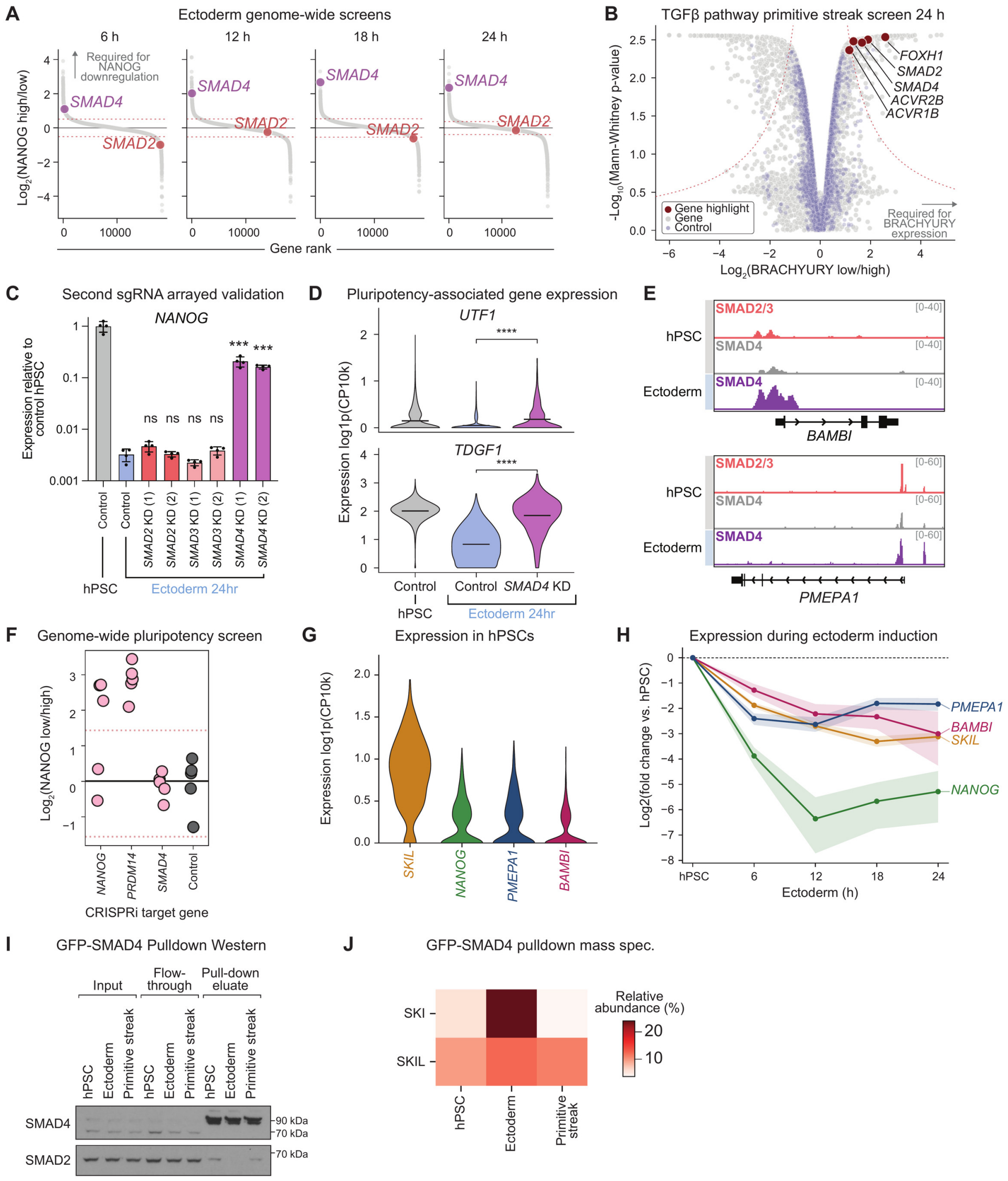
SMAD4 is required for NANOG silencing independently of SMAD2 and SMAD3. **(A)** Genes ranked by phenotype in the genome-wide ectoderm CRISPRi screen at each timepoint. SMAD4 and SMAD2 are highlighted. Dotted lines, ±2 SD of the non-targeting sgRNA distribution at that timepoint. **(B)** Gene-level phenotypes from the genome-wide CRISPRi screen at 24 h of primitive streak differentiation, plotted as in Fig. 3B. TGFβ pathway components (FOXH1, SMAD2, SMAD4, ACVR2B, ACVR1B) are highlighted. **(C)** As in Fig. 4C, showing both independent sgRNAs per target gene. NANOG mRNA at 24 h of ectoderm differentiation in control and SMAD2-, SMAD3-, or SMAD4-knockdown cells, measured by qPCR and plotted relative to control hPSCs. Points, technical duplicates from each of n = 2 independent differentiations performed in parallel; bars, mean ± SD; statistics performed on biological replicate means. One-way ANOVA on log₂-transformed values with Dunnett’s multiple comparisons test against control ectoderm; ***p < 0.001; ns, not significant. **(D)** Expression of the pluripotency-associated genes *UTF1* (top) and *TDGF1* (bottom), measured by Perturb-seq in control hPSCs and in control and SMAD4-knockdown cells at 24 h of ectoderm differentiation (n = 6,154, 2,050 and 555 cells, respectively). Controls carry non-targeting sgRNAs. Violins, per-cell expression as log1p(CP10k); horizontal lines, mean. Two-sided Wilcoxon rank-sum test with Benjamini–Hochberg correction, *SMAD4* knockdown versus control ectoderm; ****adjusted p < 0.0001. **(E)** SMAD2/3 and SMAD4 occupancy at the *BAMBI* and *PMEPA1* loci. SMAD2/3 in hPSCs, from published ChIP-seq in H9 hPSCs (*84*); SMAD4 in hPSCs and at 24 h of ectoderm differentiation, measured by CUT&RUN. Signal range shown at right of each track. **(F)** Phenotypes for the indicated genes in the genome-wide CRISPRi screen performed in pluripotency media, plotted as in Fig. 3D. Positive values indicate genes required for NANOG expression. Dotted lines, ±2 SD of the non-targeting sgRNA distribution. **(G)** Expression of *SKIL*, *NANOG*, *PMEPA1* and *BAMBI* in undifferentiated hPSCs (n = 904 cells), shown as log1p(CP10k) per cell. **(H)** Pseudobulk expression of *PMEPA1*, *BAMBI*, *SKIL* and *NANOG* during ectoderm induction, measured by scRNA-seq and plotted as log_2_ fold change relative to hPSCs. Shaded bands, 95% confidence intervals from bootstrap resampling of cells. n = 904 (hPSC), 1,048 (6 h), 765 (12 h), 801 (18 h), 787 (24 h). **(I)** GFP-SMAD4 pulldown from hPSCs and from ectoderm and primitive streak cells, analyzed by immunoblot. Input, flow-through, and pull-down eluate are shown for each condition. SMAD2 is included as a known SMAD4 partner. Performed in RUES2 hPSCs carrying a GFP-SMAD4 knock-in. **(J)** SKI and SKIL abundance in GFP-SMAD4 pulldowns from RUES2 hPSCs, ectoderm, and primitive streak cells, quantified by TMT mass spectrometry. Color, relative abundance (%). n = 3 biological replicates.

**Fig. S6.**
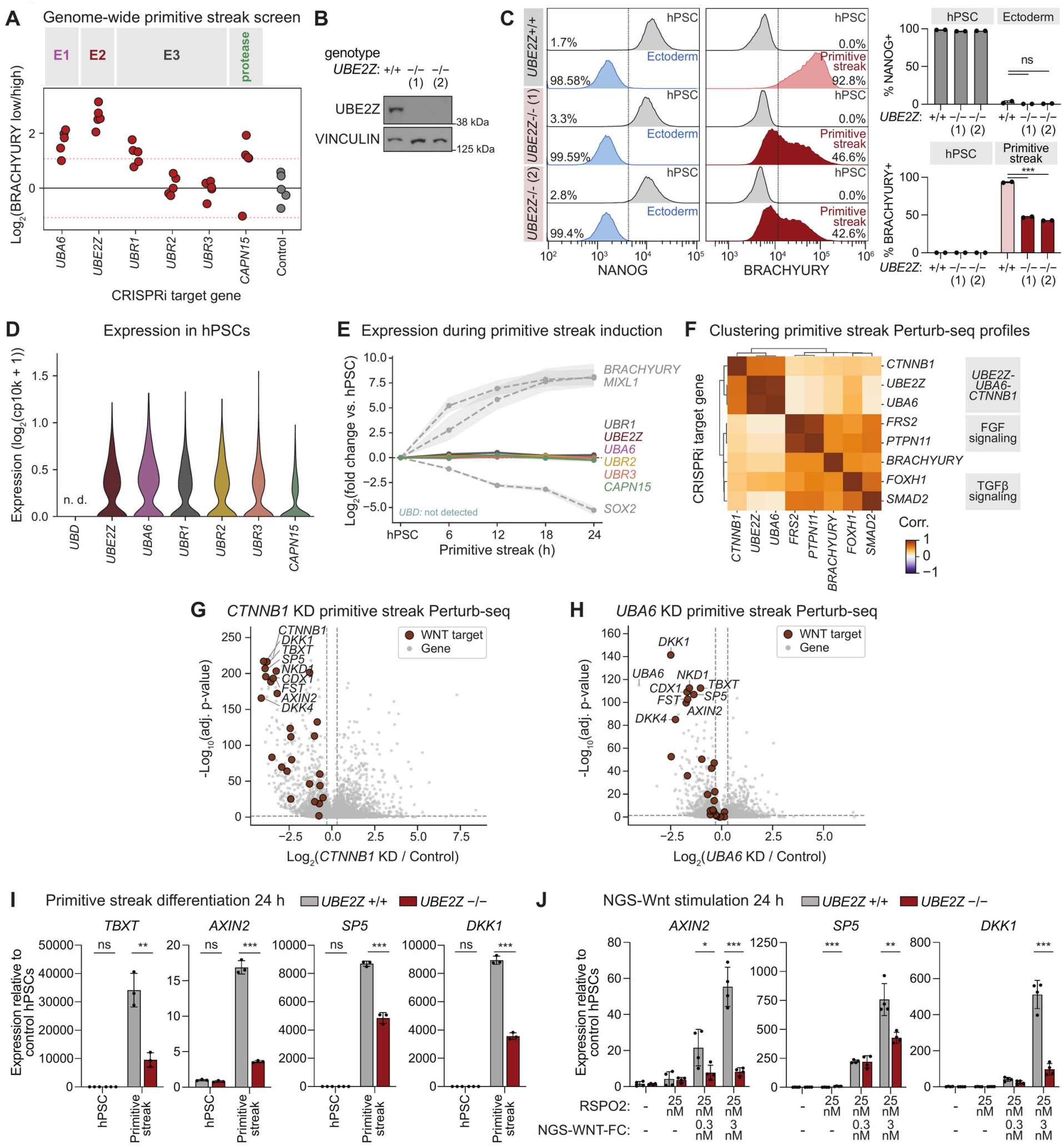
Validation of UBE2Z-dependent WNT amplification during primitive streak differentiation. **(A)** sgRNA-level phenotypes in the genome-wide primitive streak CRISPRi screen at 24 h for components of the UBA6–UBE2Z–UBR ubiquitin cascade and for CAPN15. Each point is one sgRNA (n = 5 per gene); non-targeting controls at right. Genes are grouped by their step in the pathway (E1, E2, E3, protease). Positive values indicate genes required for BRACHYURY expression. Dotted lines, ±2 SD of the non-targeting sgRNA distribution. **(B)** UBE2Z protein in UBE2Z⁺^/^⁺ and two independent UBE2Z⁻^/^⁻ hPSC clones, measured by western blot. VINCULIN, loading control. **(C)** Lineage marker acquisition in UBE2Z⁺^/^⁺ and two independent UBE2Z⁻^/^⁻ clones. Left, flow cytometry histograms of NANOG after 24 h in ectoderm media and BRACHYURY after 24 h in primitive streak media, with cells maintained in pluripotency media shown for reference; percentages indicate cells within the marked gate. Right, quantification of %NANOG⁺ and %BRACHYURY⁺ cells by genotype. Individual values from n = 2 independent differentiations. **(D)** Expression of cascade components and *UBD* in hPSCs, measured by scRNA-seq and shown as log₂(CP10k + 1). n.d., not detected. **(E)** Pseudobulk expression of *UBA6*, *UBE2Z*, *UBR1*, *UBR2*, *UBR3* and *CAPN15* during primitive streak induction, measured by scRNA-seq and plotted as log_2_ fold change relative to hPSCs. *BRACHYURY*, *MIXL1* and *SOX2* are shown for reference; *UBD* was not detected at any timepoint. Shaded bands, 95% confidence intervals from bootstrap resampling of cells. n = 904 (hPSC), 826 (6 h), 752 (12 h), 769 (18 h) and 926 (24 h) cells. **(F)** Pairwise Pearson correlation between primitive streak Perturb-seq perturbation phenotypes, computed on pseudobulk log_2_ fold changes across the top 2,000 variable genes and hierarchically clustered. **(G)** Volcano plot of transcriptome-wide effects of *CTNNB1* knockdown during primitive streak differentiation, measured by Perturb-seq. Dark red, WNT target genes; grey, all other genes. **(H)** As in (G), for *UBA6* knockdown. **(I)** WNT target gene expression in *UBE2Z*⁺^/^⁺ and *UBE2Z*⁻^/^⁻ cells, in pluripotency media and at 24 h of primitive streak differentiation, measured by qPCR and plotted relative to control hPSCs. Mean ± SD, n = 3 independent differentiations performed in parallel; **p < 0.01, ***p < 0.001; ns, not significant. **(J)** WNT target gene expression in *UBE2Z*⁺^/^⁺ and *UBE2Z*⁻^/^⁻ cells treated for 24 h with the indicated combinations of RSPO2 and the surrogate WNT agonist NGS-WNT-FC, measured by qPCR and plotted relative to control hPSCs. CDM2, basal media without WNT agonist. Mean ± SD, n = 2 independent differentiations performed in parallel; *p < 0.05, **p < 0.01, ***p < 0.001.

**Fig. S7.**
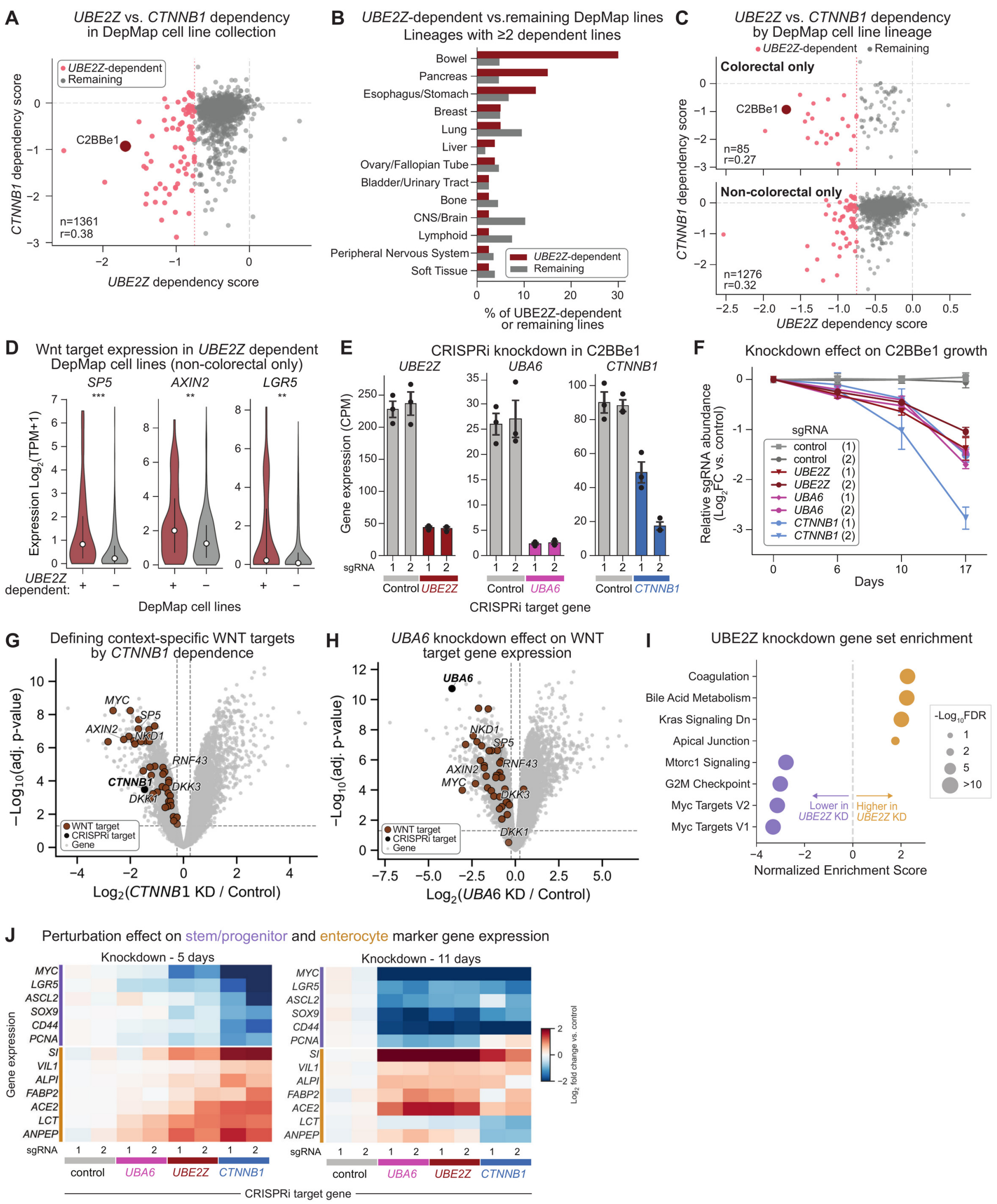
UBE2Z dependency across cancer cell lines and transcriptional consequences of UBE2Z loss in C2BBe1 cells. **(A)** *UBE2Z* and *CTNNB1* dependency across DepMap cell lines (CRISPR, DepMap Public 26Q3+Score, Chronos). Each point is one cell line. Pink, lines classified as UBE2Z-dependent (*UBE2Z* gene effect < −0.75; n = 80); grey, remaining lines; dark red, C2BBe1. Dotted red line, dependency threshold; dashed grey lines, zero. n = 1,361; Pearson r = 0.38, p = 4 × 10^-47^. **(B)** Lineage composition of UBE2Z-dependent cell lines. For each lineage with at least two UBE2Z-dependent lines, bars show the percentage of UBE2Z-dependent lines (dark red; n = 80) and of remaining DepMap lines (grey; n = 1,281) belonging to that lineage. Lineages are OncoTree annotations, ordered by number of dependent lines (ties alphabetical). Bowel-lineage lines (83 of 85 colorectal) are enriched among *UBE2Z*-dependent lines (odds ratio = 8.6, p = 5.3 × 10^-12^; two-sided Fisher’s exact test). **(C)** As in (A), separated by lineage. Top, colorectal (OncoTree “Bowel”) lines only: n = 85 (24 *UBE2Z*-dependent), Pearson r = 0.27, p = 0.013. Bottom, non-colorectal lines: n = 1,276 (56 UBE2Z-dependent), Pearson r = 0.32, p = 1.4 × 10^-31^. **(D)** Expression of canonical WNT target genes in *UBE2Z*-dependent versus remaining non-colorectal cancer cell lines, from DepMap Public 26Q3 RNA-seq; colorectal (“Bowel”) lines excluded. Lines with expression data were included: n = 54 dependent, n = 1,157 remaining. White circles, median; black lines, interquartile range. Two-sided Mann–Whitney U test: *SP5*, p = 6.7 × 10^-6^; *AXIN2*, p = 0.0021; LGR5, p = 0.0092. **p < 0.01, ***p < 0.001. **(E)** CRISPRi knockdown validation in C2BBe1 cells. *UBE2Z*, *UBA6* and *CTNNB1* expression in cells carrying two independent sgRNAs against each gene or two non-targeting control sgRNAs, measured by RNA-seq after 5 days of knockdown and plotted as counts per million. Points, individual replicates; mean ± SEM, n = 3. **(F)** As in Fig. 5J, with *CTNNB1* knockdown included. Growth of C2BBe1 cells carrying the indicated CRISPRi sgRNAs over 17 days, measured as relative sgRNA abundance and plotted as log_2_ fold change versus control sgRNAs. Two independent sgRNAs per target gene. Mean ± SD, n = 2. **(G)** Defining the context-specific C2BBe1 WNT target gene set. Volcano plot of transcriptome-wide effects of *CTNNB1* knockdown in C2BBe1 cells after 5 days, measured by RNA-seq. Genes from a curated WNT target list that were significantly downregulated upon *CTNNB1* knockdown (adjusted p < 0.05; n = 41) define the C2BBe1 WNT target gene set used in (H). Dark red, WNT target genes; black, the CRISPRi target; grey, all other genes. Dashed lines, adjusted p = 0.05 and |log₂ fold change| = 0.25. **(H)** As in (G), for 16 days of *UBA6* knockdown, with the WNT target set defined in (G) highlighted. **(I)** Gene set enrichment analysis of the UBE2Z knockdown transcriptional phenotype after 9 days in C2BBe1 cells, performed against the MSigDB Hallmark collection. Hallmark gene sets plotted by normalized enrichment score; point size, −log_10_ FDR. Orange, enriched among genes upregulated upon UBE2Z knockdown; purple, enriched among downregulated genes. **(J)** Stem/progenitor and enterocyte marker gene expression in C2BBe1 cells carrying the indicated CRISPRi sgRNAs, after 5 days (left) and 11 days (right) of knockdown, measured by RNA-seq. Color, log_2_ fold change relative to the mean of control sgRNAs. Two independent sgRNAs per target gene.

**Fig. S8.**
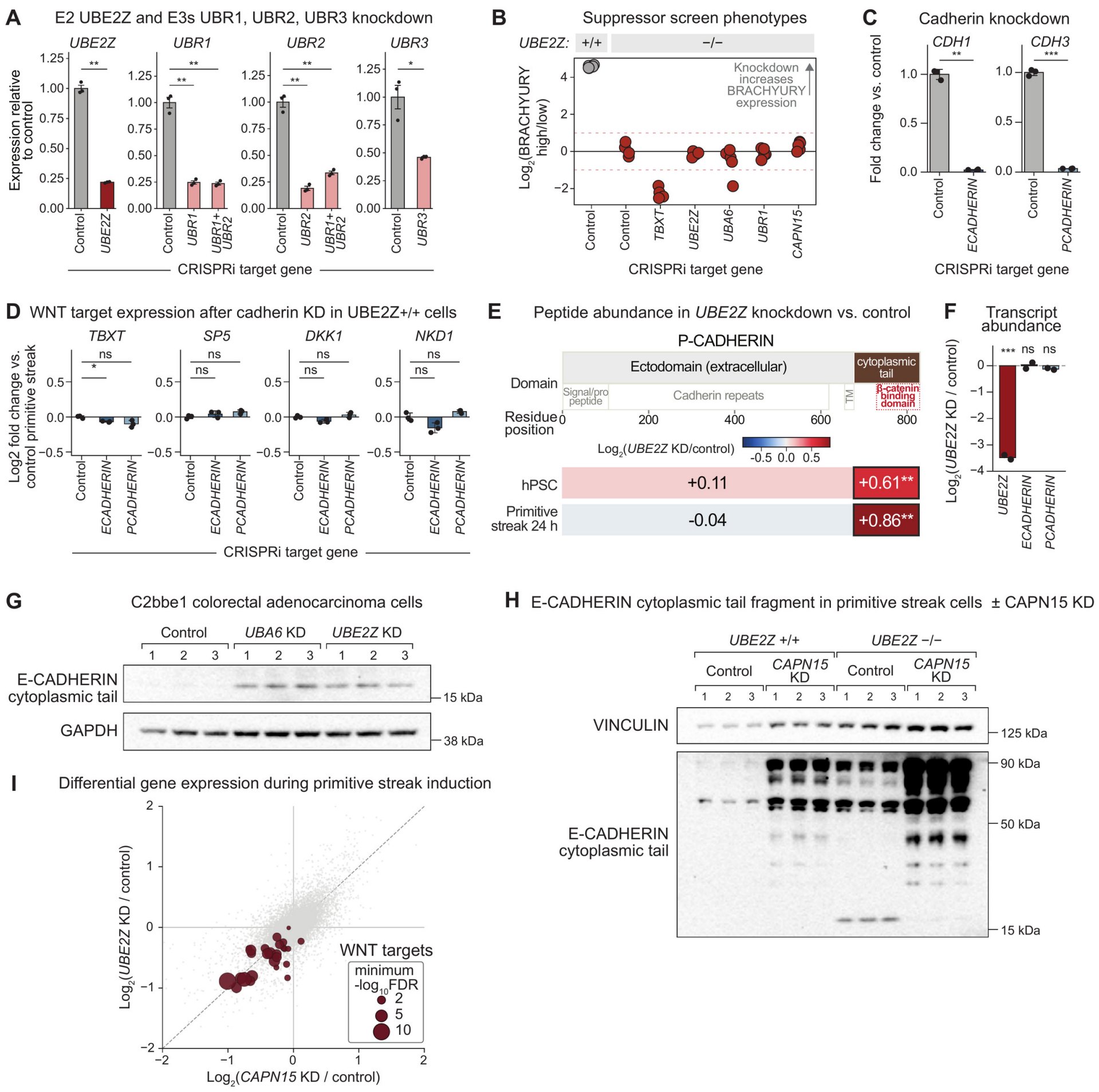
Suppressor screen controls and extended analysis of *CAPN15*-dependent E-CADHERIN fragment accumulation. **(A)** Knockdown validation for the experiment in Fig. 6A. Target mRNA in CRISPRi knockdown cells relative to non-targeting control, measured by RNA-seq (counts per million, normalized to the mean of control replicates). Points, individual replicates; mean ± SEM, n = 3 biological replicates. Two-sided Welch’s t-test versus control, Holm–Šídák-corrected within each panel; *p < 0.05, **p < 0.01. **(B)** Controls for the *UBE2Z*⁻^/^⁻ suppressor screen. sgRNA-level phenotypes for the indicated target genes; positive values indicate knockdowns that increased BRACHYURY expression. *UBE2Z*⁺^/^⁺ and *UBE2Z*⁻^/^⁻ control populations are shown at left. Dotted lines, ±2 SD of the non-targeting sgRNA distribution. **(C)** Knockdown validation for the experiment in Fig. 6D. *E-CADHERIN* and *P-CADHERIN* mRNA in the corresponding CRISPRi knockdown cells relative to non-targeting control, measured by RNA-seq. Mean ± SD, n = 3; **p < 0.01, ***p < 0.001. **(D)** Negative control for Fig. 6D. WNT target gene expression at 24 h of primitive streak differentiation in UBE2Z⁺^/^⁺ cells with *E-CADHERIN* or *P-CADHERIN* knockdown, measured by RNA-seq and plotted as log_2_ fold change relative to *UBE2Z*⁺^/^⁺ control primitive streak. Mean ± SD, n = 3; ns, not significant. **(E)** As in Fig. 6E, for P-CADHERIN. Peptide abundance in *UBE2Z*-knockdown relative to control cells, in hPSCs and at 24 h of primitive streak differentiation, aggregated within the indicated domains of the P-CADHERIN protein. Values, log_2_ fold change. n = 3 replicates; **p < 0.01. **(F)** *UBE2Z*, *E-CADHERIN* and *P-CADHERIN* transcript abundance in *UBE2Z*-knockdown relative to control primitive streak cells, measured by Perturb-seq and plotted as log_2_ fold change. n = 453 UBE2Z-knockdown and 3,601 non-targeting control cells (single-sgRNA cells only). Two-sided Wilcoxon rank-sum test with Benjamini–Hochberg correction; ***adjusted p < 0.001; ns, not significant. **(G)** E-CADHERIN cytoplasmic tail fragment in C2BBe1 colorectal adenocarcinoma cells carrying non-targeting control, *UBA6*, or *UBE2Z* CRISPRi sgRNAs. GAPDH, loading control. n = 3 biological replicates. **(H)** E-CADHERIN cytoplasmic tail fragment in *UBE2Z*⁺^/^⁺ and UBE2Z⁻^/^⁻ cells after 24 h of primitive streak differentiation, with either *CAPN15* knockdown or non-targeting control. VINCULIN, loading control. n = 3 biological replicates. **(I)** Comparison of transcriptional changes after *CAPN15* and *UBE2Z* knockdown during primitive streak induction, measured by bulk RNA-seq (Benjamini–Hochberg FDR; two independent sgRNAs per target gene and two non-targeting control sgRNAs, each in n = 3 biological replicates). Each point is one gene plotted as log_2_ fold change relative to non-targeting control cells; Pearson r = 0.64. Dark red, WNT target genes defined by *CTNNB1* dependence in primitive streak (see Materials and Methods). Point size, minimum −log_10_ FDR across the two comparisons. Dashed line, y = x.

**Table S1. CRISPRi hPSC and differentiation screen phenotypes.** Gene-level phenotype scores and Mann–Whitney P values for all 18,642 scored genes, across the hPSC, primitive streak and definitive ectoderm screens at each timepoint.

**Table S2**. **Gene expression programs identified by cNMF.** Gene spectra for the 25 gene expression programs derived from the Perturb-seq data of perturbed hPSCs before and after ectoderm and primitive streak induction, with transcriptome-wide loadings.

**Table S3. UBE2Z*^-/-^* suppressor screen phenotypes.** Gene-level phenotypes and Mann–Whitney P values from the CRISPRi suppressor screen in *UBE2Z^-/-^* hPSCs differentiated toward primitive streak. Positive scores indicate rescue of BRACHYURY expression.

**Table S4. Context-specific WNT target gene sets.** WNT target gene sets defined by *CTNNB1* dependence in each context (26 in primitive streak, 41 in C2BBe1), with the underlying fold changes and adjusted P values.

**Table S5. Oligonucleotide sequences.** Sequences of sgRNA protospacers, dual-sgRNA eBlocks, Perturb-seq reverse transcription and indexing primers, and qPCR primers.

**Table S6**. **FACS-based validation sublibraries**. Target gene, protospacer and sublibrary assignment for each element of the hPSC, primitive streak, ectoderm and control sublibraries.

**Table S7. Perturb-seq sublibraries.** Target gene, protospacer and sublibrary assignment for each element of the primitive streak and ectoderm Perturb-seq sublibraries.

**Table S8. Materials.** Antibodies, cell lines, plasmids, recombinant proteins, small molecules, kits, deposited datasets and software, with source and identifier.

